# High-efficiency compact prime editors engineered by sequence-function mapping

**DOI:** 10.64898/2026.12.02.770766

**Authors:** Steven Erwood, Emily Zhang, Reese M. Caldwell, Jack A. Queenan, Angel Gonzalez-Valero, Brian H. Shim, Vasilii S. Vaganov, Keyede Oye, Kate Y. Lee, Isaac P. Witte, B. Tanner Baldwin, Mattijs Bulcaen, David R. Liu

**Affiliations:** Merkin Institute of Transformative Technologies in Healthcare, Broad Institute of MIT and Harvard, Cambridge, MA, USA; Department of Chemistry and Chemical Biology, Harvard University, Cambridge, MA, USA; Howard Hughes Medical Institute, Harvard University, Cambridge, MA, USA; Department of Chemical Biology, Harvard Medical School, Boston, MA, USA

## Abstract

Prime editing (PE) is a versatile clinical method for programmable genome editing that does not require double-strand DNA breaks or donor DNA templates. High-efficiency prime editing has generally required the use of the DNA-binding domain of *Streptococcus pyogenes* Cas9 (SpCas9), which imposes constraints on delivery and targeting due to its large size and specific PAM requirement. Here, we comprehensively profile the mutation–function landscape of a *Staphylococcus aureus* Cas9 (SaCas9) prime editor and use the resulting data to engineer both the SaCas9 protein and pegRNA scaffold. The resulting SaPE system improves prime editing efficiency 10-fold on average across 12 endogenous loci and therapeutically relevant targets in cultured cell lines, and 19-fold on average in primary cells following transient delivery. The engineered SaPE corrected a diverse library of 2,000 pathogenic mutations in human cells with mean and median improvements in prime editing efficiency of 9.4-fold and 3.0-fold, respectively, compared to the canonical SaCas9 prime editor. While the engineered guide RNA scaffold benefited nuclease, base, and prime editing efficiencies, the engineered SaCas9 protein variants primarily benefit prime editing, demonstrating that the DNA-binding protein sequence determinants of base editing and prime editing efficiency differ. Grafting alternative PAM-interacting domains into SaPE generated chimeric PE systems with a commonly found PAM (NNGG) that on average outperform even SpCas9 prime editors, enabling efficient prime editing at otherwise poorly edited sites. Finally, we show that the compact size of the engineered SaCas9 prime editors, which are 945 bp smaller in coding sequence than SpCas9 prime editors, improves AAV-mediated prime editing efficiencies *in vivo*, outperforming SpCas9-PE by 1.5- to 6.5-fold across three mouse tissues at two mutually compatible target genomic sites. These findings establish engineered SaCas9-family prime editors as compact, efficient, and PAM-distinct alternatives to SpCas9 prime editors and demonstrate a systematic strategy to broaden the targeting scope and utility of prime editing systems.

---

Installing precise, user-defined changes at any chosen position in the genomes of living systems has been a longstanding ambition of the life sciences. Recent advances in genome editing, including the discovery of natural CRISPR nucleases^1^ and the development of base editing^2,3^ (BE) and prime editing^4^ (PE) have begun to realize this goal, with broad impact already realized across human health, agriculture, and basic biology. BE couples Cas9 with a deaminase, enabling facile installation of transition mutations^2,3^. PE uses a CRISPR-Cas nickase and a reverse transcriptase to perform programmable target-primed reverse transcription, enabling precise substitutions, insertions, deletions and combinations thereof downstream of a prime editing guide RNA (pegRNA)-directed nick^4^. Unlike nuclease-based approaches, prime editing operates without requiring double-strand breaks or exogenous donor DNA templates, reducing the frequency of indels, large deletions, and chromosomal rearrangements. The versatility and precision of prime editing have driven its adoption across diverse areas including basic research, biotechnology, and agriculture^5,6^. PE has also enabled the development of new genetic medicines, including the clinical application of *ex vivo* PE of *NCF1* as an effective therapeutic strategy for chronic granulomatous disease in patients^7^ and the clinical application of *in vivo* PE of *ATP7B* to treat Wilson disease^8^.

We and others have improved virtually every component of prime editors to enhance editing efficiency, product purity, and versatility. Protein engineering, laboratory evolution, and AI-guided redesign of reverse transcriptases yielded PE variants with enhanced processivity and on-target activity^9,10^; engineered pegRNAs (epegRNAs) that incorporate structured 3’ motifs protect against exonucleolytic degradation and enhance editing efficiency^11–13^; Cas9 modifications and fusion to RNA-binding domains boost editing activity^14–16^; and evasion or modulation of DNA repair processes improve the frequency of edit incorporation^14,17^. These efforts all used prime editors that include Cas9 nickase from *Streptococcus pyogenes* (SpCas9). While a limited number of studies have explored non-SpCas9 nickase domains^18–21^, PE using non-SpCas9 domains to date has suffered from low editing efficiencies and restrictive PAM requirements.

Delivering editing agents to disease-relevant tissues remains a central challenge for therapeutic genome editing. Adeno-associated virus (AAV), constrained by a ∼4.7 kb packaging limit, remains the primary clinically established vector for accessing several important tissues such as the central nervous system. However, SpCas9 prime editors far exceed the single-AAV packaging size limit. Even when split across two AAVs, each half typically exceeds the canonical packaging limit, reducing packaging efficiency and in vivo potency^22^. These size constraints leave little room for accessory modules that enhance editing efficiency such as the La domain^15^ or DNA repair modulators^14,17^.

In this study, we aimed to increase the efficiency of prime editing using *Staphylococcus aureus* Cas9 (SaCas9), a compact Cas9 ortholog with robust nuclease and base editing activity^23,24^ but low prime editing efficiency^14^. Although PE lacks the strict DNA-binding location constraints imposed by double-strand break repair and base editing, prime editing efficiency declines as the distance between the nick and the intended edit increases, which in practice limits PE efficiency at sites distal from the protospacer-adjacent motif (PAM)^25–28^. Expanding the PAM sequences compatible with high-efficiency PE could therefore enable shorter nick-to-edit distances at sites poorly served by SpCas9. An efficient SaCas9 prime editor would complement SpCas9 PE through different PAM requirements (NNGRRT vs NGG, respectively, where R=A or G) and ortholog-specific targeting efficiencies, alongside its much more compact size relative to SpCas9 (1,053 vs 1,368 amino acids; **Fig. 1a**).

**Figure 1.**
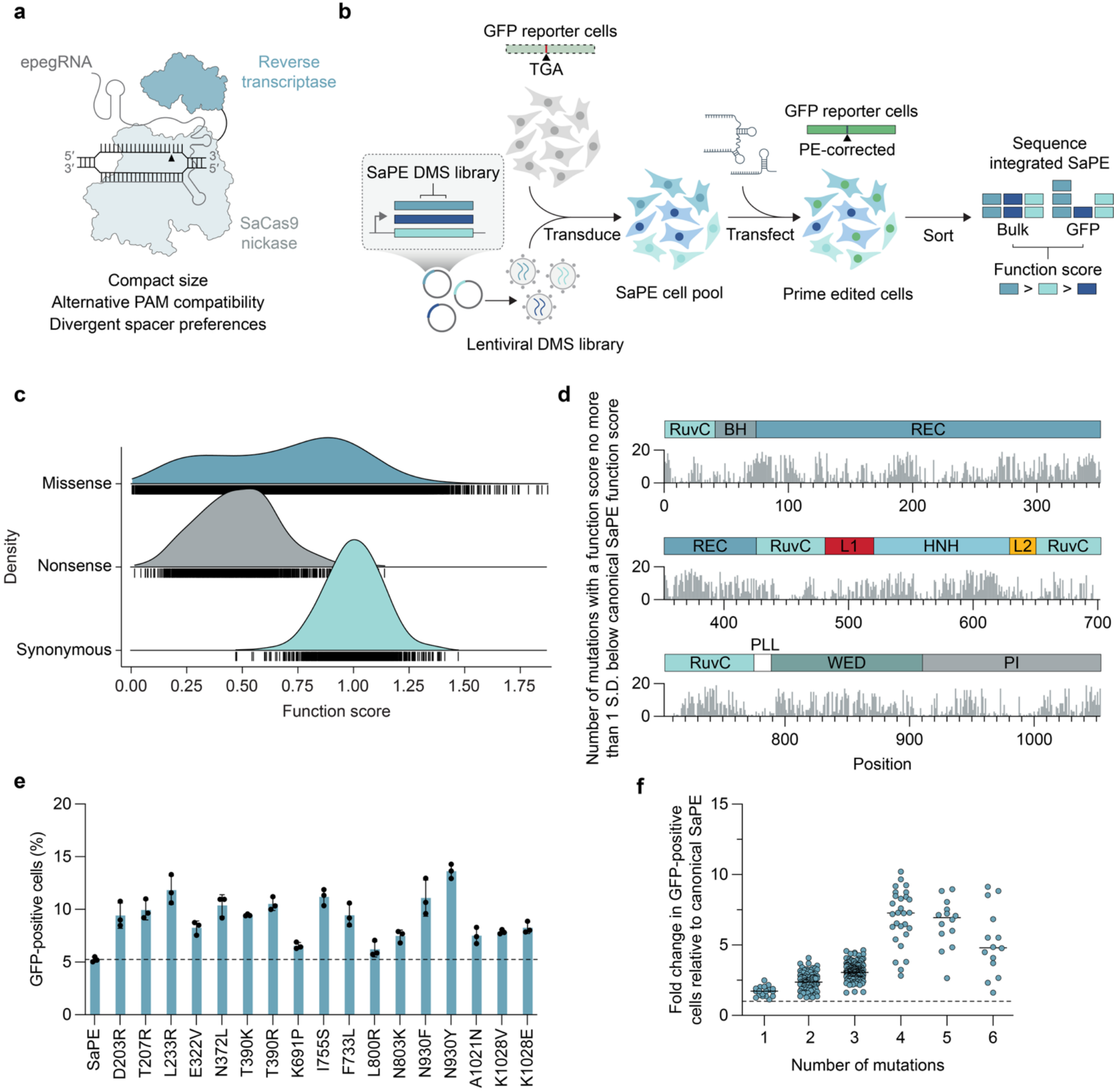
Sequence-function mapping of an SaCas9-based prime editor. (**a**) Schematic of an SaCas9-based prime editor. (**b**) Schematic of deep mutational scanning strategy to map the sequence-function landscape of an SaCas9-based prime editor. (**c**) Distribution of function scores, defined as each variant’s enrichment in the GFP-positive population relative to the bulk population, normalized to the mean enrichment of synonymous variants in the same library, for each mutation class. (**d**) Mutability of an SaCas9-based prime editor represented as the number of mutations whose function score was no more than one standard deviation below the function score of canonical SaPE. (**e**) Percentage of GFP-positive cells from prime editing using each of the indicated SaCas9 mutants. Data are plotted as the mean±SD of n=3 independent biological replicates. (**f**) Fold change in GFP-positive cell percentages of higher-order SaCas9 prime editor variants relative to canonical SaCas9. Horizontal bar indicates the mean.

To deeply understand and extensively engineer SaCas9-based prime editors, we mapped the sequence–function landscape across more than 20,000 amino acid substitutions and 566 epegRNA scaffold variants. We identified prime editing-enhancing mutations in both components and combined them to generate engineered SaCas9 prime editors with several-fold improvements in editing efficiency across diverse genomic loci. These mutations point to epegRNA abundance and DNA engagement as features that may disproportionately affect PE efficiency compared to nuclease and base editing activity. Engineered SaCas9 domains can also benefit the efficiency of nuclease editing and base editing, albeit to a smaller extent than prime editing, revealing differences in the Cas9 sequence determinants of BE versus PE outcomes. We further expand the targeting scope of these systems by engineering chimeric compact Cas9 architectures with NNGG PAM-interacting domains. The resulting compact prime editors match or exceed SpCas9-based systems in average activity while enabling efficient editing at sites otherwise inaccessible to SpCas9-based editors. Finally, we show that the compact size of engineered SaCas9 prime editors substantially improves AAV packaging and supports more efficient in vivo prime editing than previous state-of-the-art SpCas9 prime editors. These findings establish prime editors with engineered SaCas9 as compact, efficient, and sequence-complementary alternatives to those with SpCas9 and highlight sequence-function mapping as a strategy for PE-specific protein engineering.

## Results

### Mapping the sequence-function landscape of an SaCas9 prime editor

To map the fitness landscape of an SaCas9 prime editor, we established a prime editing reporter cell line that quantitatively reports editing activity. We adapted a previously validated SaCas9 PE target site^14^ by installing a premature termination codon (PTC) and embedded the modified site in-frame at a GFP locus permissive to small insertions^29^. Prime editing-mediated reversion of the PTC restores the GFP open reading frame, yielding GFP fluorescence as a direct readout of editing activity. We genomically integrated a single copy of this reporter cassette into HEK293T cells and isolated a clonal population.

To validate the reporter system, we transduced cells with one of three SaCas9 PE variants—SaPE1, SaPE2, or SaPEmax—that differ in their reverse transcriptase (RT) domain, with PE1 and PE2 using the wild-type and engineered M-MLV RT we previously used during the development of prime editing^4^. We transfected each population with an epegRNA and nicking guide RNA (ngRNA) to revert the PTC and quantified reporter activation and editing outcomes. We found that the percentage of GFP-positive cells strongly correlated with the measured editing efficiency of the integrated reporter cassette (**Extended Data Fig. 1a,b**) and recapitulated the expected relative activities of each RT domain^4,14^.

We next adapted this reporter for pooled high-throughput profiling using fold-enrichment in the GFP-positive fraction (‘enrichment score’) compared to the unsorted population as a measure of variant activity. To confirm the feasibility of this approach, we transduced reporter cells with a lentiviral pool encoding SaCas9 fused to either the PE1 or PE2 reverse transcriptase^4^, then transfected an epegRNA and ngRNA to revert the PTC. We quantified the relative abundance of each variant using high-throughput sequencing (HTS) of the integrated editor cassettes, finding an average of 16-fold enrichment of PE2 over PE1 in the GFP-positive population (**Extended Data Fig. 1c**), consistent with the substantially higher efficiency of PE2-mediated prime editing over that of PE1^4^. These findings establish our GFP reporter as a quantitative readout for pooled screening of SaCas9 prime editor variants.

We used this reporter to perform a pooled deep mutational scan (DMS) of SaCas9 within the PEmax architecture^4^, hereafter referred to as SaPE (**Fig. 1b**). All prime editors in subsequent experiments were based on this architecture and are named according to their Cas9 domain, with the ‘max’ suffix omitted (for example, SpPE denotes SpCas9 PEmax). We constructed a library encoding all 20,007 possible single amino acid substitutions in SaCas9, along with 1,123 synonymous and 1,062 nonsense variants as positive and negative controls. For each variant, we computed a ‘function score’ by normalizing its enrichment in the GFP-positive population to the average of synonymous variants in the same library. Replicate function scores were correlated (Pearson r=0.81, **Extended Data Fig. 1d**) and were well-separated between synonymous and nonsense variants (**Fig. 1c**, **Supplementary Table 1**). The established RuvC-inactivating substitutions D10A, E477A, H701A and D704A exhibited low function scores in our DMS data (**Extended Data Fig. 1e**) and were intolerant of amino acid substitution, consistent with the requirement for non-target strand (NTS)^30^ cleavage for target-prime reverse transcription during prime editing^4^.

To systematically interpret the mutational landscape of SaCas9, we computed a ‘mutability score’^31^ for each position, defined as the number of amino acid substitutions with a function score no more than one standard deviation below the library-specific synonymous baseline (**Fig. 1d, Supplementary Table 2**). Across the dataset, 44% of conservative mutations met this function-score threshold, compared with 30% of non-conservative mutations (**Supplementary Table 2**). Mean mutability scores varied substantially between structural domains (**Extended Data Fig. 1f**), with the strongest constraint at the phosphate-lock loop (mean mutability score of 1.2) and greater substitution tolerance in the HNH domain, REC domain and REC–NUC linker loop (means of 7.9, 7.2 and 7.2, respectively). Strongly constrained domains included the RuvC domain (mean of 4.4), PAM-interacting domain (mean of 4.9), and nuclease lobe linker L2 (mean of 2.7), as well as the bridge helix and nuclease lobe linker L1 (mean of 4.5 and 5.0, respectively). The WED domain was moderately tolerant of substitutions (mean of 6.4). The mutability landscape within individual domains was heterogeneous, with REC, RuvC, WED, and PAM-interacting domains containing extended regions of high mutability interspersed with strongly constrained segments.

The constraints identified by our DMS recapitulate established roles for these domains in Cas9 and prime editing function. The RuvC domain mediates nicking of the DNA strand required for prime editing^4^, and the phosphate-lock loop facilitates target DNA unwinding^32^, consistent with their strong constraint in our DMS. The PAM-interacting domain showed low mutation tolerance, consistent with its role in PAM recognition^30^, albeit with somewhat higher tolerance at PAM-distal regions. HNH nuclease activity is not required for prime editing^4^, reflected in its high mutability. However, the existence of sharply constrained residues within HNH suggests that some of its features remain functionally important for prime editing, potentially through structural contributions to RuvC positioning or conformational transitions during target engagement.

With the SaPE DMS data in hand, we next sought to engineer SaPE for improved activity. We identified 435 amino acid substitutions across 262 positions whose function scores exceeded 1.5 standard deviations above the synonymous mutation baseline (**Supplementary Table 1**). These substitutions were distributed across all domains of the protein other than the phosphate-lock loop. Within this broad landscape, a structurally interpretable subset of enriched substitutions converged on nucleic-acid-proximal surfaces. D203, T207, L233, T390, L800, and N930 lie near the guide RNA scaffold, target strand, non-target strand, or PAM nucleotides, and their substitution preferences were consistent with altered local protein–nucleic-acid engagement. These findings indicate that DMS nominated epegRNA and DNA engagement as one tunable determinant of SaPE efficiency.

To test whether the DMS could identify substitutions that improve prime editing, we selected 17 high-scoring substitutions for individual validation, giving preference to positions at which multiple related amino acid replacements yielded elevated function scores. These SaPE variants were cloned into plasmid vectors and transfected into the HEK293T reporter cell line, with functional editing measured as the percentage of GFP-positive cells (**Fig. 1e**). All 17 variants increased editing relative to canonical SaPE, with fold improvements averaging 1.7-fold and ranging from 1.1- to 2.5-fold (**Fig. 1e**).

Following individual validation, we pursued iterative combinatorial engineering, using activity measured in the GFP reporter assay to guide the design of subsequent rounds. We first assessed pairwise combinations of these mutations (n=101), finding that most combinations were additive or synergistic, with a mean 2.4-fold improvement in editing efficiency (**Fig. 1f**). Based on the activities observed in the pairwise experiments, we selected 12 substitutions for further combination and evaluated 198 triple-mutant variants, observing a mean 3.1-fold improvement in prime editing efficiency over canonical SaPE (**Fig. 1f**). Notably, many of the highest-performing variants shared two substitutions, N930Y and K1028E (**Supplementary Table 3**). Based on this finding, we prioritized N930Y and K1028E in subsequent designs and evaluated 28 variants containing four mutations. These four-mutation constructs produced the largest observed gains in PE efficiency, with a mean 7.0-fold improvement (**Fig. 1f**). We further observed that a subset of the most active constructs also contained a third mutation in the PAM-interacting domain, A1021N, and therefore generated variants containing five or six mutations (n=13 and n=14, respectively) incorporating N930Y, K1028E and A1021N alongside additional high-performing mutations identified in earlier combination rounds. Although many variants with five or six mutations maintained elevated activity, the mean improvement declined compared to the four-mutation variants (6.5-fold and 5.2-fold mean improvement for the five- and six-mutation variants, respectively), with many otherwise beneficial mutations frequently reducing activity in higher-order variants (**Fig. 1f**, **Supplementary Table 3**).

In total, we evaluated more than 20,000 individual amino acid substitutions in SaPE and combined activity-enhancing mutations into 354 assayed higher-order SaPE variants. Deep mutational scanning thus enabled both interrogation of Cas9 function in the prime editing context and the engineering of SaPE variants with large gains in editing efficiency at the reporter site.

### Engineering the SaCas9 guide scaffold for improved prime editing

In parallel to our efforts to engineer the SaPE protein, we also sought to understand and improve the SaPE epegRNA scaffold. Modest changes to Cas9 gRNA scaffolds have been reported to improve expression and editing efficiencies^33^. To discover epegRNA scaffold changes that enhance PE in an unbiased way, we systematically profiled constraints on the SaCas9 scaffold using the same PE reporter cell line as our DMS experiments using a lentiviral library of epegRNA scaffold variants. We assayed 566 scaffold variants comprising 252 single-base substitutions, 288 paired-base substitutions and 26 paired-base deletions, together with the canonical scaffold and 99 randomized-scaffold negative controls. We transduced the reporter cell line with the epegRNA scaffold library, delivered canonical SaPE by transfection, and derived a function score for each variant by quantifying its enrichment in the GFP-positive population relative to the bulk population and normalizing this enrichment to that of the canonical epegRNA scaffold. Replicate function scores were highly correlated (R^2^=0.94, **Supplementary Fig. 1a**) and negative control sequences were uniformly depleted (**Supplementary Fig. 1b**).

The majority of epegRNA scaffold positions were highly intolerant to mutation, with most substitutions and deletions resulting in reduced function scores (**Supplementary Table 4,** **Fig. 2a**). However, the distal repeat:anti-repeat duplex exhibited greater tolerance to sequence variation (**Fig. 2a**), with multiple mutations maintaining or enhancing activity. This is consistent with prior functional and structural work indicating that the upper crRNA:tracrRNA stem is comparatively modular, whereas Cas9 recognition is concentrated within the distorted internal loop and surrounding core scaffold elements^30,34^. Furthermore, epegRNA scaffold variants carrying mutations that disrupted the poly-U tract early in the repeat:anti-repeat were among the most highly enriched (**Fig. 2a, Supplementary Table 4**), consistent with previous studies showing that the wild-type sequence can function as an effective terminator of RNA polymerase III transcription^33,35^.

**Figure 2.**
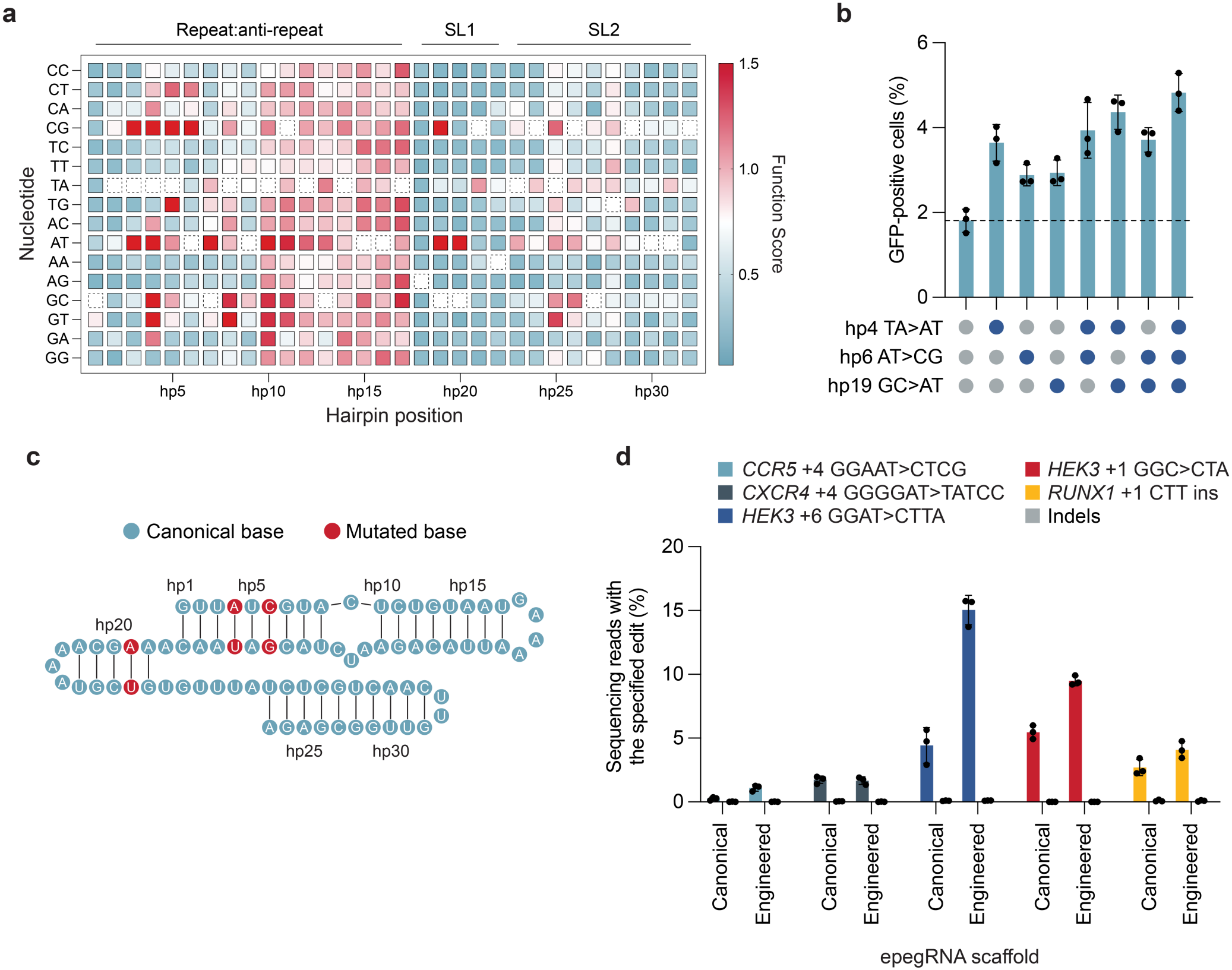
Prime editing guide RNA (epegRNA) scaffold engineering. (**a**) Heatmap illustrating the function scores of each paired-base change across the SaCas9 epegRNA scaffold. (**b**) Percentage of GFP-positive cells from prime editing with each of the indicated epegRNA scaffold variants. Data are plotted as the mean ± the standard deviation of n=3 independent biological replicates. (**c**) Schematic of the engineered SaCas9 epegRNA scaffold, corresponding to the variant in **b** with all three indicated base pair mutations. (**d**) Prime editing activity at the indicated genomic loci using either the wild-type or engineered epegRNA scaffold. Data are plotted as the mean±SD of n=3 independent biological replicates.

From this screen, we selected six highly enriched epegRNA scaffold variants for further validation. We individually tested these variants in an arrayed format using transfection-based delivery of plasmids encoding each epegRNA. All six variants increased prime editing efficiency relative to the canonical epegRNA scaffold, resulting in a 1.3- to 2.0-fold increase in the average percentage of GFP-positive cells. These results indicate that our screen accurately identified epegRNA scaffold sequence variants that enhance prime editing efficiency with canonical SaPE (**Supplementary Table 5,** **Fig. 2b**). We next asked whether combining beneficial mutations could further improve activity. We generated and tested all possible combinations of the six validated variants. Among these combinations, three mutations at hairpin positions 4, 6, and 19 (hp4 TA>AT, hp6 AT>CG, hp19 GC>AT)—hereafter referred to as the ‘engineered guide RNA scaffold’—produced the greatest increase in prime editing efficiency in the GFP reporter system, increasing the percentage of GFP-positive cells by an average of 2.7-fold relative to the canonical epegRNA scaffold (**Supplementary Table 5,** **Fig. 2b,c**).

Given the strong effect of poly-U tract disruption in the epegRNA scaffold screen and its likely effect on Pol III termination of epegRNA transcription, we assessed whether each of these three mutations individually or combinatorially influenced epegRNA abundance by RT-qPCR. Each single mutation increased epegRNA abundance relative to the canonical epegRNA scaffold, and this increase was maintained across all pairwise combinations and the triple engineered scaffold (**Extended Data Fig. 2**). These results suggest that the enhanced activity of the engineered epegRNA scaffold is associated with increased epegRNA abundance, nominating epegRNA abundance as a candidate bottleneck that limits SaPE prime editing efficiency.

Finally, we tested whether the engineered epegRNA scaffold improved editing broadly across endogenous loci. Across five sites tested in HEK293T cells, the engineered epegRNA scaffold increased editing efficiency at four sites, while the fifth site showed comparable editing efficiency to that using the canonical epegRNA scaffold (**Fig. 2d**). Together, these results identify epegRNA abundance as a determinant of SaCas9 prime editing efficiency and demonstrate that the engineered epegRNA scaffold can improve editing efficiency substantially across diverse genomic loci with canonical SaPE.

### Defining the generalizability of SaCas9 prime editing improvements

Our DMS and epegRNA scaffold screens separately identified activity-enhancing changes in isolation: protein variants were evaluated with the canonical epegRNA scaffold, and epegRNA scaffold variants were evaluated with canonical SaPE. We next asked whether these gains generalized across endogenous loci and whether protein and epegRNA scaffold engineering could be combined for further improvements. We selected ten of the most active combinatorial SaPE protein variants (referred to as SaPE-e1 to SaPE-e10, **Supplementary Table 6**) and evaluated their performance across multiple genomic sites in HEK293T cells. Across four endogenous loci, engineered SaPE protein variants increased editing efficiency compared to canonical SaPE, although the magnitude of improvement varied by target (**Fig. 3a**). Addition of the engineered epegRNA scaffold improved editing at three of four sites tested, with no effect at the fourth site (**Fig. 3b**), indicating that epegRNA scaffold and enzyme engineering are compatible and can be combined for further gains. The best-performing enzyme variant varied by locus, however, with no single engineered enzyme offering superior efficiency across all four tested sites (**Supplementary Table 7**).

**Figure 3.**
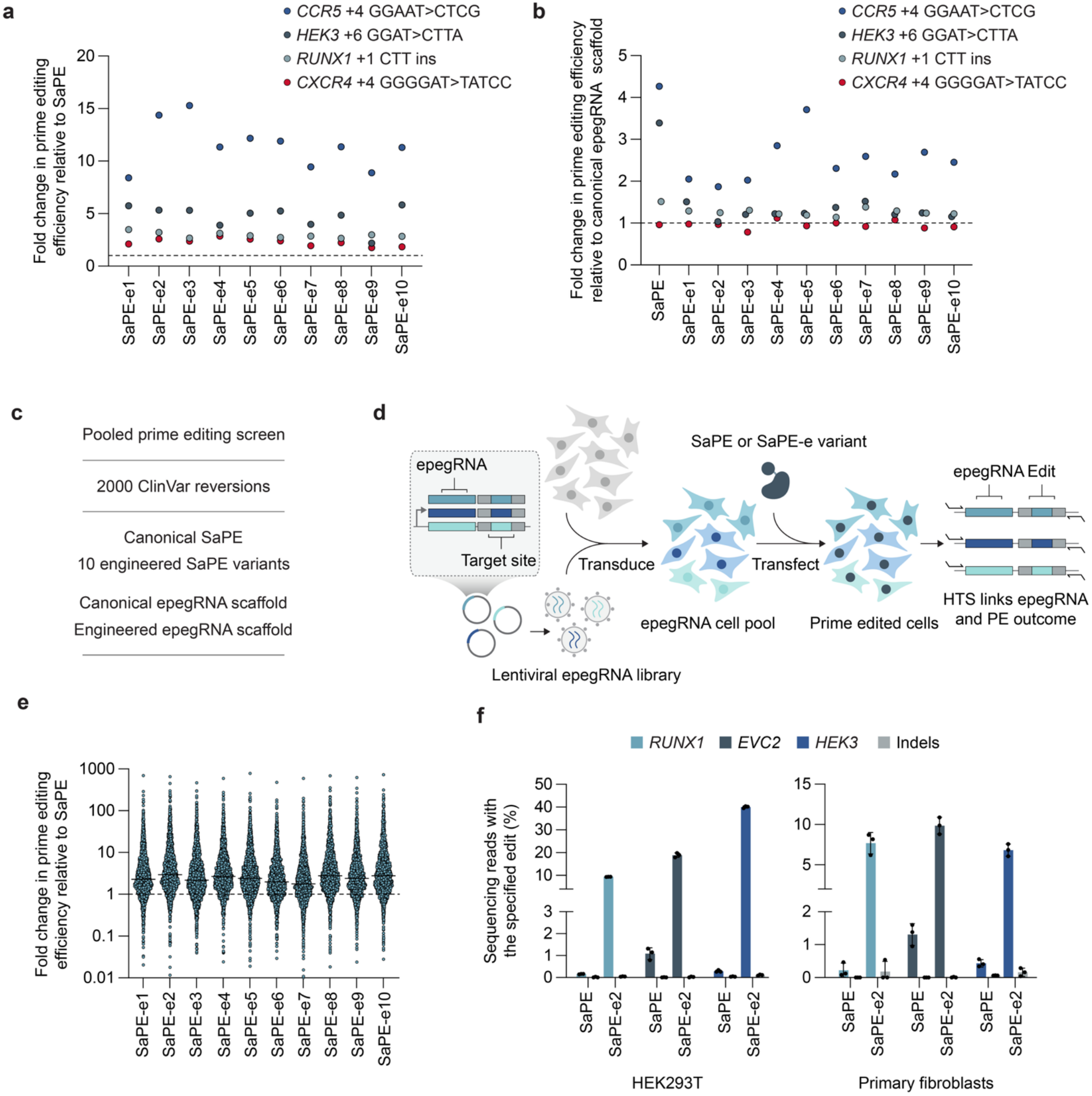
Engineered SaPE enzymes greatly improve prime editing outcomes. (**a**) Fold change in editing efficiency at the indicated genomic loci when comparing engineered SaPE proteins with the engineered epegRNA scaffold relative to canonical SaPE protein with the canonical epegRNA scaffold. Unprocessed prime editing values can be found in **Supplementary Table 7**. (**b**) Fold change in editing efficiency at the indicated genomic loci with the engineered epegRNA scaffold relative to the canonical epegRNA scaffold. Unprocessed prime editing values can be found in **Supplementary Table 7**. (**c**) The composition of the lentiviral self-targeting prime editing screen used to compare the panel of engineered SaPE enzymes. (**d**) Schematic of lentiviral self-targeting prime editing screen used to compare the panel of engineered SaPE proteins. (**e**) Fold change in prime editing efficiency of each engineered SaPE protein relative to canonical SaPE at each site in the lentiviral self-targeting screen. Horizontal bars indicate the median. (**f**) Prime editing efficiencies at each of the indicated genomic loci with eVLP-delivered canonical SaPE or SaPE-e2. Data are plotted as the mean±SD of n=3 independent biological replicates.

To identify the SaPE variant offering the highest generalized performance, we designed a pooled prime editing screen to compare the performance of SaPE-e1 to SaPE-e10 across a large, therapeutically relevant set of target sites. We constructed a self-targeting lentiviral library comprising 2,000 epegRNAs designed to correct 2,000 pathogenic variants curated from ClinVar (**Fig. 3c**). Each epegRNA in the library was paired in cis with a corresponding synthetic target sequence harboring the mutation to be corrected. We transduced cells with the library and subsequently transfected plasmids expressing either canonical SaPE or one of the engineered variants (SaPE-e1 to SaPE-e10). Following editing, we collected genomic DNA and sequenced the integrated lentiviral cassette to quantify editing outcomes, enabling direct comparison of editing efficiency for each variant across all target sites (**Fig. 3d**). Engineered SaPE variants increased editing efficiency compared to canonical SaPE across most of the library. Although the magnitude of improvement varied among target sites, an SaPE architecture with an engineered protein variant and/or engineered scaffold outperformed canonical SaPE at 99% of sites tested (**Fig. 3e, Supplementary Table 8**). SaPE-e2, containing mutations D203R, T390K, L800R, N930Y, A1021N and K1028E, exhibited the highest target-wise improvement among the engineered variants, with per-target editing efficiency with canonical scaffold increasing by a mean of 3.1-fold and median of 1.9-fold. Incorporating the engineered scaffold, the fully engineered SaPE-e2 architecture outperformed fully canonical SaPE by a mean of 9.4 fold and a median of 3.0-fold (**Fig. 3e**). SaPE-e2 with the engineered scaffold increased editing efficiency compared to canonical SaPE at 88% of targets, including greater than two-fold improvement at 66% of targets with non-zero baseline editing. These data demonstrate that engineered SaPE variants broadly improve prime editor performance across thousands of clinically relevant mutations and identify SaPE-e2 as the most effective generalist SaPE variant.

To assess whether these improvements extend across different delivery modalities and cell types, we generated SaPE engineered virus-like particles (eVLPs) and evaluated editing efficiency at three endogenous loci in HEK293T cells and primary human fibroblasts. Across all loci tested, SaPE-e2 outperformed canonical SaPE, with average improvements ranging from 17- to 140-fold in HEK293T cells and 7.5- to 35-fold in primary fibroblasts (**Fig. 3f**). These large fold-improvements partly reflect low canonical SaPE activity in the eVLP format, suggesting that SaPE-e2 mitigates bottlenecks of SaCas9 prime editing that particularly impede eVLP delivery.

Together, these results demonstrate that engineered SaPE variants and epegRNA scaffolds can improve prime editing across multiple target sites, delivery modalities, and cell types, with the magnitude of improvement varying by experimental context.

### Biochemical characterization of engineered SaCas9

To better understand how the six SaPE-e2 mutations alter SaCas9 function, we next biochemically characterized their effects on PAM recognition and nuclease activity. Three of the six substitutions in SaPE-e2 (N930Y, A1021N, and K1028E) fall within the PAM-interacting domain, raising the possibility that this engineered enzyme might alter PAM recognition in addition to increasing prime editing activity. Notably, A1021N and L800R modify positions that were recently incorporated into an extensively engineered SaCas9 variant with relaxed PAM preferences^36^. We therefore cloned nuclease-active versions of wild-type SaCas9 and SaCas9-e2 and used HT-PAMDA^37^ to profile their PAM requirements. As expected, wild-type SaCas9 exhibited a strong NNGRRT PAM preference (**Extended Data Fig. 3a, Supplementary Table 9**). By contrast, SaCas9-e2 retained preferential activity on canonical NNGRRT PAMs but displayed a more relaxed PAM profile, with reduced dependence on T at the sixth PAM position and measurable activity on NNGRRV PAMs, where V=A, C, or G (**Extended Data Fig. 3a, Supplementary Table 9**). These findings indicate that the SaPE-e2 mutations modestly relax the in vitro PAM preference of SaCas9 while preserving strongest activity on canonical NNGRRT PAMs. In addition, SaCas9-e2 nuclease depleted canonical NNGRRT substrates more rapidly than wild-type SaCas9 nuclease across the PAMDA time course, consistent with its increased intrinsic activity (**Extended Data Fig. 3b**).

We next sought to characterize the biochemical parameters governing the improved cleavage profile observed for SaCas9-e2 nuclease. We performed in vitro kinetic endonuclease activity assays using purified nuclease–guide RNA complexes and synthetic double-stranded DNA substrates corresponding to three genomic targets: *HEK3*, *EMX1*, and *RUNX1*. SpCas9 was paired with its canonical guide RNA scaffold, whereas SaCas9 was paired with the engineered guide RNA scaffold. For the *RUNX1* target, a permissive spacer design enabled characterization of both SpCas9 and SaCas9 at the same cleavage site. Due to the single-turnover activity of SpCas9 rendering it a stoichiometric reagent, and the more classical multi-turnover catalysis observed for SaCas9, we reasoned that maintaining a large excess of RNP to substrate would impose pseudo-single-turnover conditions on both enzymes, enabling direct kinetic comparison irrespective of their differing catalytic mechanisms.

Using an established FRET-based assay that reports on endonuclease activity for SpCas9 and SaCas9^38^, we collected kinetic traces across these three genomic targets. Pseudo-first-order kinetic analyses reveal a consistent improvement in binding affinity (lower dissociation constant K_D, app_) for the SaCas9-e2 nuclease compared to wild-type SaCas9 across all tested genomic sites, suggesting that the SaCas9-e2 mutations confer tighter binding interactions with DNA substrates (**Extended Data Fig. 3c-e**). Indeed, we observed that the maximum apparent cleavage rate constant (k_cleavage, app_) of SaCas9-e2 was comparable to or less than that of wild-type SaCas9 or SpCas9 for all tested sites, suggesting that binding affinity, but not cleavage rate, is the primary driver of the enhanced observed endonuclease activity of SaCas9-e2 nuclease (**Extended Data Fig. 3c-e**). Together, these data convey that the engineered mutations in SaCas9-e2 enhance endonuclease activity primarily by stabilizing RNP-substrate interactions rather than accelerating cleavage, and suggest substrate engagement as a key mechanistic lever for prime editing improvement.

### Characterization of engineered SaCas9 and guide RNA variants as a nuclease

To determine whether these activity enhancements generalize beyond prime editing, we evaluated the engineered SaCas9 domain and guide RNA scaffold in a nuclease setting. We designed a self-targeting library comprising 6,000 elements, each encoding a guide RNA targeting a pathogenic variant from ClinVar together with its corresponding target sequence. The pooled library was cloned into a lentiviral vector, packaged into lentivirus, and used to generate a stable HEK293T cell pool. Cells were subsequently transfected with either wild-type SaCas9 or SaCas9-e2 nuclease (**Extended Data Fig. 4a**). Across 6,000 target sites, the engineered guide RNA scaffold increased target-matched indel formation by a median of 1.8-fold when paired with either wild-type SaCas9 or SaCas9-e2 (**Supplementary Table 10**). In contrast, when the guide RNA scaffold was held constant as either wild-type or engineered scaffold, SaCas9-e2 increased the per-target indel rate by a median of 1.2-fold and 1.1-fold with the canonical and engineered scaffolds, respectively(**Extended Data Fig. 4b**), indicating that the contribution of the e2 mutations to nuclease activity is modest compared with their effect in the prime editing context. Combining SaCas9-e2 with the engineered guide RNA scaffold increased target-matched indel formation by a median of 2.1-fold relative to wild-type SaCas9 with the canonical guide RNA scaffold.

### Characterization of engineered SaCas9 and guide RNA variants as base editors

Given the modality-dependent effects observed for nuclease and prime editing, we next asked how these engineered components influence adenine and cytosine base editing outcomes. We introduced the SaPE-e2 mutations into SaABE8e^39^, SaCBE6b^40^, and SaCas9 nuclease, and evaluated their effects using pooled, self-targeting lentiviral libraries. For ABE and CBE, we selected 3,000 ClinVar pathogenic single-nucleotide variants with target bases within the canonical SaCas9 base editing window (**Extended Data Fig. 5a**). A single spacer was tested per target, with each spacer paired with either the canonical or engineered guide RNA scaffold (**Extended Data Fig. 5a**). ABE and CBE libraries were packaged separately into lentivirus, transduced into HEK293T cells, and the resulting cell pools were transfected with either SaABE8e-e2, SaCBE6b-e2, or their wild-type counterparts.

Across positions 5–13 of the editing window, the engineered guide RNA scaffold broadly improved base editing regardless of whether it was paired with the canonical or engineered base editor protein. With canonical SaABE8e and SaCBE6b, the engineered guide RNA scaffold increased editing at 79% of ABE target sites and 80% of CBE target sites, raising mean editing efficiencies from 15% to 27% for ABE and from 18% to 30% for CBE (**Extended Data Fig. 5b,c**, **Supplementary Table 11, Supplementary Table 12**). By contrast, the engineered enzyme alone produced smaller increases in editing efficiency: with the canonical guide RNA scaffold, SaABE8e-e2 and SaCBE6b-e2 both increased average editing levels by 1.4-fold (**Extended Data Fig. 5b,c**). The benefit of using SaCas9-e2 in these base editors remained modest even when paired with the engineered guide RNA scaffold, indicating that the engineered guide RNA and protein improvements act largely independently, and that the SaPE-e2 mutations do not enhance base editing to the same extent as prime editing.

Our characterization of SaCas9-e2 prime editors, nucleases, and base editors indicate that the engineered guide RNA scaffold and the SaCas9-e2 mutations have distinct effects on different editing modalities. The improved guide RNA scaffold benefited all three editing modalities, consistent with its higher intracellular level, while the SaCas9-e2 protein mutations preferentially benefit prime editing—suggesting that they enhance Cas9 functions that limit PE efficiency but do not necessarily impede nuclease or base editing efficiency.

### Off-target characterization of engineered SaCas9 nuclease, base, and prime editors

To evaluate the off-target activity of engineered SaCas9 nuclease, base editor, and prime editor systems, we chose two well-characterized spacers in *EMX1* that are compatible with both SaCas9 and SpCas9^23^. We evaluated editing at the on-target sites and three validated off-target sites per enzyme per spacer, comparing SaCas9, SaCas9-e2, and SpCas9 in nuclease, ABE8e, CBE6b, and PEmax formats. At these spacers, SaCas9-e2 did not substantially increase on-target nuclease, ABE, and CBE editing efficiencies compared to SaCas9, while the engineered guide RNA scaffold increased on-target activity by 1.1- to 1.9-fold (**Extended Data Fig. 4c,e**, **Extended Data Fig. 6a-d**), potentially reflecting differences between the self-targeting lentiviral screen format and plasmid-based editing of endogenous sites. Off-target nuclease editing and base editing were elevated for the engineered enzymes compared to wild-type SaCas9 regardless of the guide RNA scaffold, with the engineered scaffold itself contributing a smaller additional increase (**Extended Data Fig. 4c,e**, **Extended Data Fig. 6a-d**). Off-target nuclease or base editing nonetheless remained lower for SaCas9-e2 than for wild-type SpCas9 at the off-target sites tested (**Extended Data Fig. 4d,f**, **Extended Data Fig. 6e,f**).

To determine whether the elevated off-target activity of the engineered base editors could be mitigated while preserving enhanced on-target editing, we generated two additional variants. First, we introduced a previously described high-fidelity SaCas9 mutation^41^, N260D, into the engineered editors. Second, we reverted the SaCas9-e2 genotype to contain just the PAM-interacting domain mutations N930Y and K1028E, corresponding to the highest-performing double-mutant combination identified. We evaluated these variants as ABEs and CBEs at the *VEGFA-8* site, measuring editing at the on-target locus and three validated off-target sites (**Supplementary Fig. 2a,b**). Both the N260D and PAM-interacting domain mutation-only variants showed reduced off-target editing compared to SaABE8e-e2 and SaCBE6b-e2, restoring off-target editing levels to those of wild-type SaCas9-derived editors.

We next assessed whether these reductions in off-target activity were accompanied by losses in endogenous target editing efficiency across five target sites (**Supplementary Fig. 2c,d**). Introduction of the N260D mutation reduced on-target editing for both ABEs and CBEs, whereas the PI-only variants largely retained the enhanced activity of SaABE8e-e2 and SaCBE6b-e2. Notably, however, the magnitude of improvement observed at endogenous loci remained substantially smaller than the gains observed in the self-targeting screening system. Together, these results suggest that restricting the engineered SaCas9 variant to N930Y+K1028E offers a practical balance between activity and specificity for base editing applications, and we therefore recommend the PI-only variants for applications in which minimizing off-target base editing is important.

Prime editing’s requirement for sequence homology between the edited flap and the genome substantially reduces off-target prime editing compared to nuclease and base editing^4,42–46^. We measured on- and off-target prime editing using canonical SaPE or SaPE-e2 at the same *EMX1*-1 and *EMX1*-2 sites, and at two additional SaCas9 sites—*EMX1*-6 and *VEGFA*—with their respective validated off-target sites^47^. At *EMX1*-2, *EMX1*-6, and *VEGFA*, neither SaPE nor SaPE-e2 resulted in detected off-target editing despite substantial increases in off-target nuclease and base editing at all three sites (**Extended Data Fig. 7a,b,e**). Among all off-target sites tested, we detected off-target prime editing only at OT1 of *EMX1*-1. This site contains substantial homology to the on-target sequence in the region templated by the epegRNA extension (**Extended Data Fig. 7c**). Consistent with homology-driven edit incorporation, *EMX1*-1 OT1 was edited by all three editors: 0.084% with SaPE, 0.28% with SaPE-e2, and 7.0% with SpPE, compared to on-target editing frequencies of 4.0%, 5.6%, and 10%, respectively (**Extended Data Fig. 7c,d**). We did not detect increases in off-target editing at the other two *EMX1*-1 OT sites, consistent with the reduced homology in their templated regions. Thus SaPE-e2 showed 25-fold lower off-target editing than SpPE at the only off-target prime editing site detected, and a 14-fold higher ratio of on-target:off-target prime editing.

More broadly, these findings suggest that prime editing may be a privileged context for engineering Cas9 activity: mutations that increase target engagement translate into larger gains in prime editing than in nuclease or base editing, and the intrinsic downstream homology requirement of prime editing mitigates off-target editing that may otherwise accompany such enhancements. For applications in which this mitigating factor is absent such as nuclease editing and base editing, pairing wild-type SaCas9 with the engineered guide RNA scaffold can offer editing efficiency gains without substantial off-target editing increases.

### Expanding the targeting capacity of engineered SaCas9 prime editors

While the NNGRRT PAM of SaCas9 enables access to some loci inaccessible to SpCas9, its restrictive PAM requirement constrains its broader utility across the genome. To address this limitation, we sought to further engineer SaCas9-derived prime editors to expand their target-site compatibility. Previous studies have shown that exchanging the PAM-interacting (PI) domain between Cas9 orthologs can expand PAM compatibility and broaden targeting range^48,49^. We therefore asked whether PI-domain-swapped SaCas9 variants could support prime editing and if the activity-enhancing mutations identified in SaPE-e2 would remain beneficial in these chimeric contexts.

We incorporated previously reported Sa-SauriCas9 and Sa-SlugCas9 PAM-interacting-domain chimeras^48,49^ into the SaPE architecture to generate Sa-SauriPE and Sa-SlugPE, respectively (**Supplementary Fig. 3a**). In the GFP reporter, Sa-SlugPE reduced mean GFP positivity to 1.1% compared to 4.4% for canonical SaPE, whereas Sa-SauriPE retained similar efficiency at 3.9% GFP positivity (**Supplementary Fig. 3b**). Direct comparison of the chimeric Sa-SauriPE with the parental SauriPE across multiple endogenous sites revealed substantial divergence in prime editing efficiencies (both higher and lower) (**Supplementary Fig. 3c**), demonstrating that sequence-dependent differences arise even between prime editors derived from closely related Cas9 orthologs. We therefore performed subsequent experiments on the Sa-SauriPE chimera, whose NNGG PAM enables substantially greater coverage of pathogenic mutations than SaPE (**Supplementary Figure 4a**).

Among the six SaPE-e2 mutations, three (D203R, T390K, and L800R) lie outside the PAM-interacting domain, while N930Y, A1021N, and K1028E fall within the PAM-interacting domain. To test whether the SaPE-e2 activity-enhancing mutations remained beneficial in the chimeric Sa-Sauri context, we generated Sa-SauriPE-e2 by grafting the three non-PAM-interacting domain SaPE-e2 mutations onto Sa-SauriPE. Notably, sequence alignment of closely related Cas9 orthologs revealed that the equivalent of the engineered N930Y and K1028E residues in SaPE-e2 are natively tyrosine and glutamate in 92% and 24% of orthologs, respectively, and correspond to Y895 and E1033 in native SauriCas9. At the third PAM-interacting domain position, the A1021G substitution also exhibited a positive enrichment score in our SaCas9 DMS, so we retained the native G1026 in the Sauri PAM-interacting domain. Therefore, in total five of the six SaPE-e2 mutations, D203R, T390K, L800R, N930Y and K1028E, were imported or preserved in Sa-SauriPE-e2.

We then designed epegRNAs and ngRNAs targeting seven endogenous loci with NNGG PAMs and tested Sa-SauriPE and Sa-SauriPE-e2 in HEK293T cells. Across the seven genomic loci tested, Sa-SauriPE-e2 improved prime editing efficiency by 1.3 to 14-fold compared to Sa-SauriPE (**Fig. 4a**). These findings show that the SaCas9 REC and WED domain mutations we identified in SaPE-e2 confer improved editing efficiencies in the chimeric Sa-SauriPE context.

**Figure 4.**
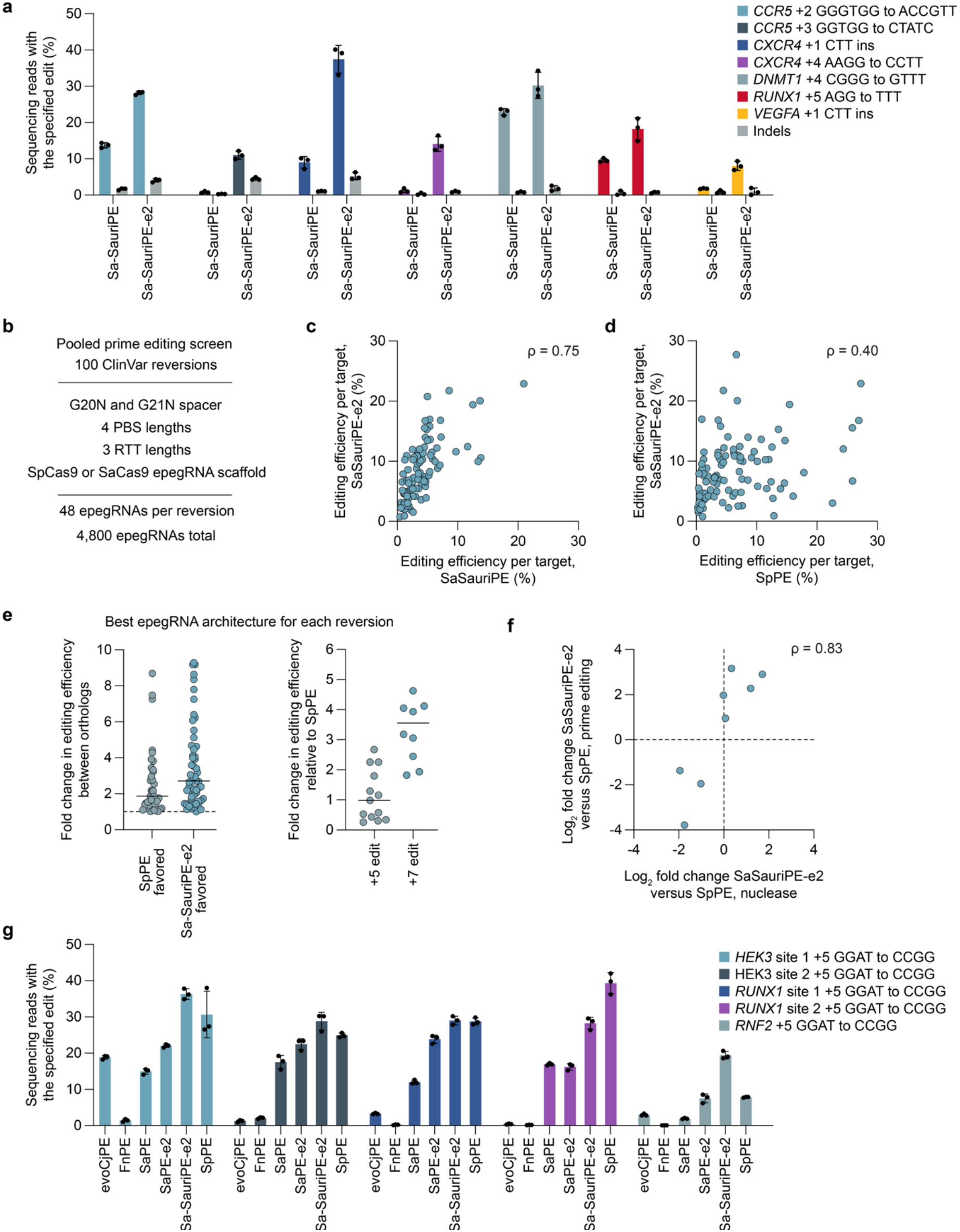
Chimeric engineered SaPE variants expand the targeting capacity of engineered SaPE and have distinct sequence preferences compared to SpPE. **(a)** Prime editing efficiency at the indicated genomic loci of Sa-SauriPE and Sa-SauriPE-e2. Data are plotted as the mean±SD of n=3 independent biological replicates. (b) The composition of the lentiviral self-targeting prime editing screen used to compare editing outcomes of Sa-SauriPE-e2 and SpPE. (c) Prime editing efficiency of Sa-SauriPE relative to Sa-SauriPE-e2. (**d**) Prime editing efficiency of Sa-SauriPE-e2 relative to SpPE. (**e**) Left, fold change in prime editing efficiency divided into sites favored by Sa-Sauri-e2 and sites favored by SpPE. Right, fold change in prime editing efficiency of Sa-SauriPE-e2 relative to SpPE at sites that selectively modify either the +5 or +7 position. Horizontal bars indicate the median. (**f**) Plot showing the relationship between relative nuclease activity and relative prime editing activity of Sa-SauriPE-e2 and SpPE. Data are plotted as the mean±SD of n=3 independent biological replicates. (**g**) Editing activity of six prime editor configurations at five mutually-compatible target sites. SaPE-e2 and Sa-SauriPE-e2 both outperformed evoCjPE and FnPE at all tested sites. Sa-SauriPE-e2 outperformed SpPE at four of five sites. Six epegRNAs were evaluated per ortholog per site, with matched RTT-PBS ranges and spacer lengths adjusted for each ortholog, with a composite PAM-disrupting edit for all orthologs (+5 GGAT>CCGG). The full editing efficiency dataset for all epegRNAs is provided in **Supplementary Table 14**.

### Sa-SauriPE-e2 and SpPE exhibit complementary target-site preferences

Having established Sa-SauriPE-e2 as an active prime editor, we next benchmarked its performance against SpPE. To enable a direct comparison, we used sites with NGGG PAMs, since the overlap between SauriCas9’s NNGG PAM and SpCas9’s NGG PAM allows both enzymes to use identical spacers and nick positions. We constructed a lentiviral self-targeting epegRNA library encoding corrections of 100 ClinVar pathogenic variants located within 15 bp of an NGGG PAM. Where possible, silent substitutions of adjacent codons were encoded alongside the corrective edit to maximize prime editing efficiency for both enzymes^14^. To account for potential ortholog-specific preferences in epegRNA architecture, we designed 24 distinct epegRNAs per variant, testing two spacer configurations (G+20 or G+21), four PBS lengths, and three RTT lengths. Each architecture was generated in parallel with either the engineered SaCas9 or SpCas9 epegRNA scaffold, yielding 48 epegRNAs per locus (**Fig. 4b**). The pooled library was packaged into lentivirus, transduced into HEK293T cells, and the resulting cell pools were transfected with either SpPE, Sa-SauriPE, or Sa-SauriPE-e2. Genomic DNA was harvested three days post-transfection and integrated lentiviral cassettes were sequenced to quantify editing outcomes for each epegRNA.

To compare optimal configurations for each prime editor, we analyzed editing by the best-performing epegRNA architectures for each enzyme. Across the library of 100 pathogenic variants, Sa-SauriPE-e2 outperformed Sa-SauriPE at 92% of sites with an average 2.7-fold increase in editing efficiency, and editing efficiencies were strongly correlated between the two editors (**Fig. 4c**, ρ=0.75, **Supplementary Table 13**), consistent with their shared enzyme backbone.

The comparison between Sa-SauriPE-e2 and SpPE was strikingly different. Editing efficiencies between the two enzymes were weakly correlated across the 100 target sites (**Fig. 4d**, ρ=0.40), indicating that despite their overlapping PAM compatibility, the two enzymes have substantially different editing capabilities at individual targets. Quantifying this divergence, Sa-SauriPE-e2 outperformed SpPE at 66% of sites by an average of 4.4-fold, while SpPE outperformed Sa-SauriPE-e2 at 33% of sites by a smaller mean of 2.4-fold (**Fig. 4e**). Sa-SauriPE-e2 thus had a modest overall activity advantage over SpPE at this set of NGGG sites, with substantial site-to-site variation among the preferences of each enzyme.

To validate the pooled screening results at endogenous loci, we selected fourteen target sites spanning a range of relative editor performance, including seven sites at which Sa-SauriPE-e2 outperformed SpPE and seven sites at which SpPE outperformed Sa-SauriPE-e2 in the pooled screen. For each site, the best-performing epegRNAs encoded adjacent silent substitutions, permitting measurement of editing at endogenous loci in wild-type HEK293T cells. Across the seven loci favoring Sa-SauriPE-e2, editing efficiencies were higher by 1.4- to 140-fold compared to SpPE, whereas across the seven loci favoring SpPE, editing efficiencies were 22- to 320-fold higher compared to Sa-SauriPE-e2 (**Extended Data Fig. 8a,b**), validating the pooled screen outcomes and confirming locus-dependent differences in editor performance.

### Factors contributing to ortholog-specific sequence preferences

Although 40% of sites showed less than a 2-fold difference in editing between Sa-SauriPE-e2 and SpPE, other sites diverged substantially, indicating that factors beyond PAM availability shape ortholog preference during prime editing. We explored two such factors. First, edits that disrupt one PAM but not the other would tend to favor the disrupted enzyme, because PAM ablation prevents re-cleavage and stabilizes the edit^4^. Among 23 sites in which the prime edit resulted in selective PAM disruption, all nine +7 edits (disrupting only the Sa-SauriPE-e2 PAM) favored Sa-SauriPE-e2 over SpPE. The thirteen +5 edits (disrupting only the SpPE PAM) showed a more variable pattern, with six favoring SpPE, six favoring Sa-SauriPE-e2, and one showing comparable editing efficiency with both (**Fig. 4e**). PAM disruption is therefore one of several contributors to the distinct sequence preferences of these enzymes.

Second, given that nuclease orthologs can exhibit locus-dependent targeting efficiencies^50^, we asked whether intrinsic differences in target engagement could explain residual variation. We selected eight targets from the screen with divergent prime editing efficiencies between Sa-SauriPE-e2 and SpPE and targeted the endogenous loci with nuclease-active Sa-SauriCas9, Sa-SauriCas9-e2, or SpCas9. Relative indel formation between SpCas9 and Sa-SauriCas9-e2 was strongly correlated with their relative prime editing efficiency at the same sites (**Fig. 4f**, Spearman ρ=0.83), suggesting that intrinsic Cas9 target engagement is a meaningful contributor to the divergent prime editing performance of these orthologs. Notably, Sa-SauriCas9-e2 nuclease yielded an average 2.8-fold increase in indel formation over wild-type Sa-SauriCas9 nuclease across all sites tested (**Extended Data Fig. 8c**)—a larger gain than the marginal effect of these mutations on native SaCas9 nuclease activity—suggesting potential compensation for suboptimal interactions in the chimeric architecture.

The one-base shift in the Sa-SauriPE-e2 PAM compared to SpPE (NNGG versus NGG) also extends the number of freely specified nucleotides between the nick and the required GG in the PAM from four to five. As a result, Sa-SauriPE-e2 PAM prime editing can occur with a shorter nick-to-edit distance—which correlates with prime editing efficiency^4,25–28^—than SpPE at 9.6% of ClinVar pathogenic mutations (**Supplementary Fig. 4b**). As one example, we demonstrated efficient correction of the clinically relevant prime editing target *ATP1A3* p.D801N^51^, which is compatible with a +1 edit using Sa-SauriPE-e2 but would require a +29 edit using SpPE (**Supplementary Fig. 4c,d**). As more prime editing campaigns are pursued to address rare diseases, these occasionally large differences in nick-to-edit distances may be decisive in developing efficient clinical editing strategies.

Together, these results establish Sa-SauriPE-e2 as a compact prime editor with activity comparable to or even higher than that of SpPE, a PAM requirement of identical frequency but shifted by one base (NNGG versus NGG), and distinct sequence preferences at individual sites. The two prime editors are therefore complementary: each enables efficient editing at some sites where the other is inefficient, thus together they expand the effective editing landscape for prime editing.

### Comparison with prime editors derived from alternative Cas9 orthologs

Having engineered SaPE and Sa-SauriPE into highly active prime editors, we next asked how they compare with previously developed prime editors using alternative Cas9 orthologs. Prime editors derived from CjCas9^18,19^ and FnCas9^20^ have been reported, but their editing performance has generally been assessed across different targets and experimental conditions. We directly compared SpPE, SaPE-e2, and Sa-SauriPE-e2 with an evolved CjCas9-based prime editor and an FnCas9-based prime editor under matched conditions. In arrayed transfection across five genomic target sites with a composite PAM and PAM-disrupting edit for all orthologs (NGGGAT> NGCCGG), the engineered SaPE-e2 and Sa-SauriPE-e2 variants outperformed the evolved CjCas9-based prime editor by an average of 14- and 22-fold, respectively, and by 62- and 110-fold when compared to FnCas9 PE (**Figure 4g**, **Supplementary Table 14**), reflecting the low editing efficiencies of evolved CjPE and FnPE. The prime editing efficiency of SaPE-e2 relative to parental SaPE ranged from 0.96- to 3.9-fold across sites, while Sa-SauriPE-e2 outperformed even SpPE at four of five sites. These data reinforce that prime editors from alternative Cas9 orthologs have generally suffered from reduced activity compared to SpCas9-based systems. By contrast, SaPE-e2 and SaSauriPE-e2 retain the distinct size and targeting properties of their parental Cas9 ortholog while achieving activity that is comparable to, and in some cases exceeds, current SpCas9-based prime editors that have been used in most prime editing studies to date.

### An engineered SaCas9 prime editor outperforms SpPE at matched target sites in vivo

One motivation for developing improved SaCas9 prime editors is their smaller size, which could enable more robust delivery in size-limited AAV vectors. Existing SpCas9-based prime editor architectures exceed the optimal packaging capacity of AAVs, resulting in heterogeneous viral preparations dominated by empty capsids or capsids containing truncated genomes^52^. This heterogeneity complicates manufacturing and confounds standardized vector dosing. We hypothesized that the smaller size of SaPE would enable more efficient AAV packaging and improved vector purity, while also permitting the incorporation of additional efficiency-enhancing modules such as the PE7 La domain^15^—potentially resulting in superior prime editing efficiency in vivo.

To benchmark the *in vivo* activity of engineered SaPE variants against SpPE, we identified a protospacer in the mouse *Pcsk9* locus that satisfied the PAM requirements of both enzymes and designed an edit introducing two tandem premature termination codons such that the edited allele disrupts the PAM sequences of both enzymes. To account for potentially distinct epegRNA preferences between the SaPE and SpPE, we performed enzyme-specific optimization of spacer, PBS and RTT lengths in a self-targeting lentiviral library using cultured mouse cells (**Extended Data Fig. 9a**). We transduced this library into the mouse B16 cell line, delivered either canonical SaPE or SpPE via plasmid transfection, and quantified editing outcomes three days post-transfection. We identified optimal designs that achieved mean editing efficiencies of 5.3% for canonical SaPE and 14% for SpPE (**Extended Data Fig. 9b**, **Supplementary Table 15**). To validate that editing efficiencies measured in the pooled screen reflected performance at the endogenous locus, we performed arrayed validation of eight epegRNA architectures per enzyme. Mean editing efficiencies at the synthetic target strongly correlated with editing outcomes at the endogenous *Pcsk9* locus (**Extended Data Fig. 9c**, R²=0.74). We next evaluated the performance of each engineered SaPE variant at the endogenous locus using the top-performing epegRNA architecture to identify the optimal enzyme. All engineered SaPE variants except for SaPE-e5 and SaPE-e9 outperformed canonical SaPE. SaPE-e10 exhibited the highest activity, achieving a mean desired editing efficiency of 14% with 0.30% indels, corresponding to a 2.2-fold improvement over canonical SaPE, which achieved 6.3% mean desired editing with 0.12% indels (**Extended Data Fig. 9d**).

To evaluate maximal editing performance under optimized conditions with an ngRNA, we incorporated a +65 ngRNA targeting a site containing a PAM compatible with both SpPE and SaPE, enabling a directly matched comparison. We tested this configuration across canonical SaPE, SaPE-e10, and SpPE in B16 cells. Canonical SaPE achieved a mean desired editing efficiency of 8.6% with 3.3% indels, while SaPE-e10 yielded 19% mean desired editing with 7.2% indels (**Fig. 5a**). Under the same optimized PE3 conditions, SpPE achieved a mean desired editing efficiency of 17% with 2.8% indels (**Fig. 5a**).

**Figure 5.**
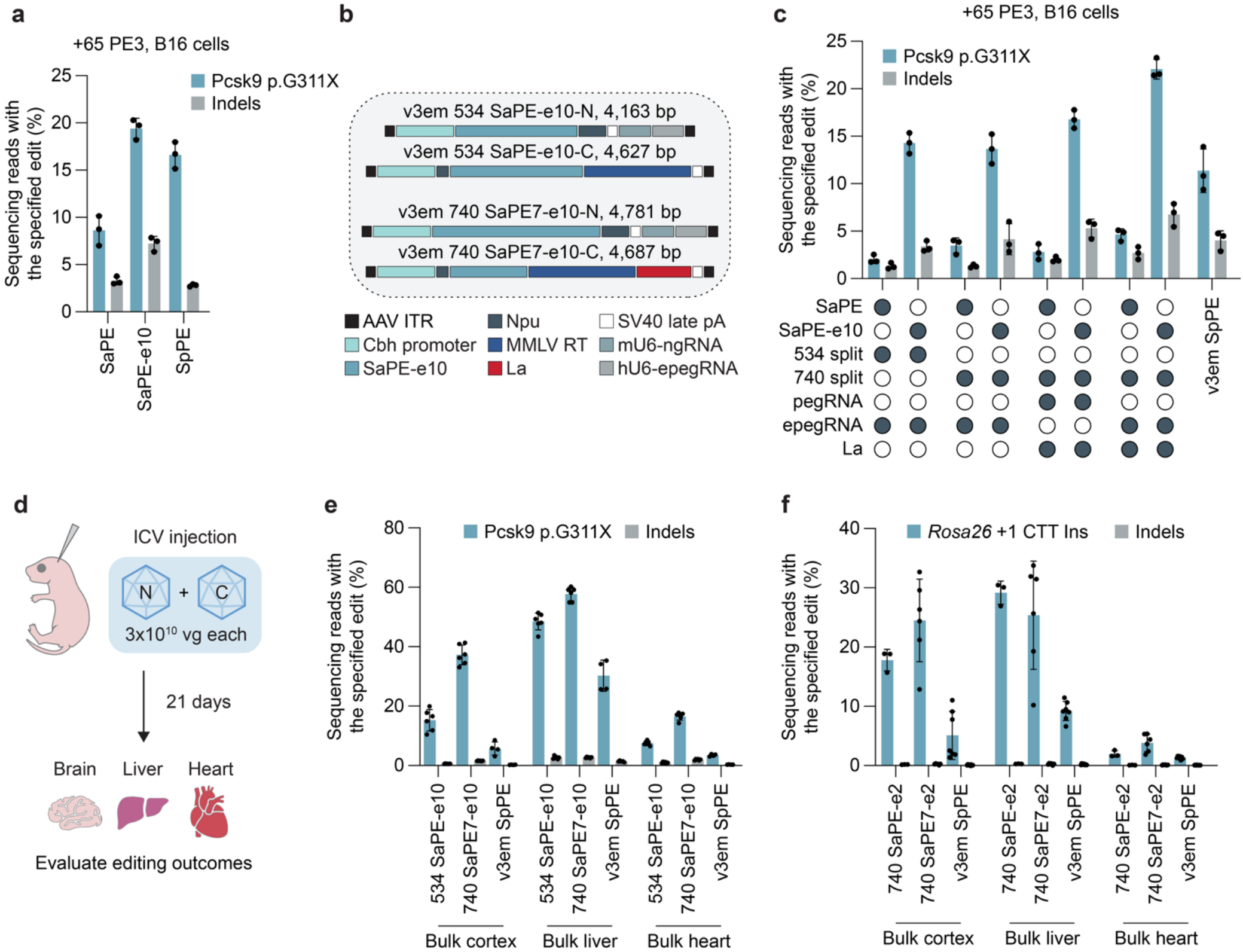
Engineered SaPE outperforms SpPE at matched *Pcsk9* and *Rosa26* targets *in vivo*. (**a**) Prime editing efficiency achieved introducing the Pcsk9 p.G311X mutation in mouse B16 cells using canonical SaPE, SaPE-e10 or SpPE. Data are plotted as the mean±SD of n=3 independent biological replicates. (**b**) Schematic illustrating the two split configurations used to package SaPE-e10 across two AAV vectors. (**c**) Prime editing efficiency at the *Pcsk9* locus in B16 cells using split vectors encoding either canonical SaPE, SaPE-e10 or SpPE. Data are plotted as the mean±SD of n=3 independent biological replicates. (**d**) Schematic illustrating the *in vivo* delivery of prime editing components targeting *Pcsk9*. (**e**) Prime editing efficiency at the *Pcsk9* locus *in vivo* using SaPE-e10, SaPE7-e10 or SpPE. Data are plotted as the mean±SD of n=4 or n=6 independent biological replicates (**f**) Prime editing efficiency and indel formation from a PE2 strategy (without ngRNAs) at the *Rosa26* locus in mouse cortex, liver and heart 21 days after AAV delivery of 740-SaPE-e2, 740-SaPE7-e2 or v3em SpPE. Data are plotted as the mean±SD of n=3, n=6 or n=7 independent biological replicates.

Although the sequence encoding SaPE is 945 bp smaller than that of SpCas9-based prime editors, SaPE still exceeds the packaging capacity of a single AAV vector and therefore requires dual-AAV delivery. We evaluated two dual-AAV configurations for SaPE. In each architecture, the SaCas9 domain was split into N- and C-terminal fragments at previously reported intradomain split sites^22^. In each design, the split was configured such that both resulting vectors were within the ∼4.7 kb AAV packaging capacity. Notably, the smaller size of SaPE enabled incorporation of the La domain^15^ within this size limit, and we generated corresponding La-containing variants for evaluation (**Fig. 5b**). All designs used a split intein system we previously optimized for dual-AAV delivery of SpCas9-based prime editors to enable reconstitution of the full-length editor *in vivo*^22^.

To benchmark the activity of these dual AAV configurations, we cloned the optimized *Pcsk9* prime editing reagents into each split architecture, using pegRNAs and epegRNAs for La-containing constructs and epegRNAs for non-La designs, and compared their performance to the established v3em SpPE dual-vector system^22^. Each split configuration was evaluated *in vitro* by co-transfecting the corresponding vector pairs into B16 cells. Three days post-transfection, genomic DNA was harvested and editing efficiencies were quantified by HTS. Editing outcomes were similar across split sites, with SaPE-e10 achieving 14% desired editing with 3.4% indels using the residue 534 split and 14% desired editing with 4.2% indels using the residue 740 split. Inclusion of the La domain increased editing for SaPE-e10 to 17% with 5.3% indels when paired with a pegRNA and to a maximum of 22.1% editing with 6.8% indels when paired with an epegRNA, approximately doubling the performance of the v3em SpPE system, which achieved 11% editing with 4.0% indels (**Fig. 5c**).

We packaged AAV9 vectors containing the residue 534-split SaPE-e10 (534-SaPE-e10) and the residue 740 split SaPE-e10 with La (740-SaPE7-e10) alongside the v3em SpPE construct. Notably, the C-terminal v3em SpPE vector exceeds 4.9 kb in size, surpassing the recommended AAV packaging limit and resulting in poor manufacturability and product purity^22,52^. Under parallel and identical production conditions, both the N- and C-terminal SaPE vectors indeed produced higher AAV titers and exhibited greater fractions of full-length packaged genomes by nanopore sequencing relative to the oversized C-terminal v3em SpPE vector (**Extended Data Fig. 9e,f**).

We next evaluated the in vivo performance of these constructs by co-injecting each pair of split AAV9 vectors via intracerebroventricular (ICV) injection into neonatal mice at a dose of 3×10^10^ vector genomes per vector half and assessing editing outcomes 21 days post-injection (Fig. 5d). Across all tissues analyzed, both split SaPE-e10 architectures outperformed v3em SpPE, with inclusion of the La domain in the 740-SaPE7-e10 construct consistently producing the highest mean editing efficiencies, averaging 4.4-fold higher than that of v3em SpPE across all analyzed tissues (**Fig. 5e**). In the brain cortex, mean editing efficiencies reached 15% and 37% for 534-SaPE-e10 and 740-SaPE7-e10, respectively, compared to 5.8% for v3em SpPE. In the liver, mean editing efficiencies reached 49% for 534-SaPE-e10 and 58% for 740-SaPE7-e10, compared to 30% for v3em SpPE, while in the heart, editing efficiencies reached 7.5% and 17% for 534-SaPE-e10 and 740-SaPE7-e10, respectively, compared to 3.5% for v3em SpPE (**Fig. 5e**). A second cohort of mice treated with the same suite of prime editors yielded similar editing outcomes (**Supplementary Fig. 5**). RT-qPCR of cortex and heart RNA showed dramatically increased N-terminal gene expression of 740-SaPE7-e10 and 534-SaPE-e10 AAVs relative to SpPE, mitigating an expression deficit previously hypothesized to limit prime editing efficiency with split-AAV SpPE architectures (**Extended Data Fig. 9g**, **Supplementary Fig. 6**)^22^. Likewise, mass spectrometry of cortical lysate detected both Cas9 peptides and M-MLV RT peptides in both SaPE-treated groups, whereas SpCas9 was not detected following v3em SpPE delivery despite the detection of M-MLV RT (**Extended Data Fig. 9h**). Together with the packaging data, these findings suggest that improved vector genome integrity arising from the smaller size of the prime editor construct, as well as increased prime editor abundance, may contribute to the enhanced in vivo editing efficiencies mediated by engineered SaPE compared with SpPE. Cas9 and M-MLV RT abundance were also higher with 740-SaPE7-e10 than with 534-SaPE-e10 (**Extended Data Fig. 9h, Supplementary Table 16**), potentially reflecting differences arising from the split site, inclusion of the La domain, or both.

To test if the advantages of engineered SaPE over SpPE extended to a second genomic site *in vivo*, we selected SaPE-e2, the most generalizable engineered variant, and a mouse *Rosa26* target compatible with both SaPE and SpPE. A lentiviral self-targeting screen of 75 epegRNA designs encoding a +1 CTT insertion identified the optimal epegRNA architecture for each enzyme (**Extended Data Fig. 10a,b, Supplementary Table 17**). In Neuro-2a cells, the highest-performing epegRNA for each editor yielded similar mean desired editing efficiencies of 12% with SaPE-e2, 13% with its La-containing derivative SaPE7-e2, and 10% with SpPE (**Extended Data Fig. 10c**).

We then compared SaPE-e2 split at residue 740 (740-SaPE-e2), its La-containing counterpart (740-SaPE7-e2), and v3em SpPE *in vivo*. All three prime editors used a PE2 configuration (lacking an ngRNA) to isolate prime editing performance from differences arising from second-strand nicking. AAVs were administered by ICV injection to postnatal day 0 mice at 3×10^10^ vector genomes per vector, and cortex, liver and heart were collected 21 days later. Both SaPE constructs achieved higher mean prime editing efficiencies than v3em SpPE across the three tissues. Mean editing efficiencies for 740-SaPE-e2, 740-SaPE7-e2, and v3em SpPE were, respectively, 18%, 25%, and 5.1% in cortex; 29%, 25%, and 9.2% in liver; and 2.0%, 3.8%, and 1.3% in heart (**Fig. 5f**), representing a 1.5- to 4.9-fold advantage for the engineered SaPE variants over SpPE.

Together, these results demonstrate improved AAV manufacturability, prime editor mRNA levels, and protein levels for *Pcsk9*-targeting engineered SaPE constructs, as well as higher mean *in vivo* editing than v3em SpPE at both *Pcsk9* and *Rosa26*. These findings highlight the value of engineering compact Cas9 orthologs for addressing AAV packaging and *in vivo* delivery constraints in prime editing.

## Discussion

Prime editor engineering has almost exclusively used SpCas9 during efforts to advance reverse transcriptases, pegRNA designs, DNA repair modulation, and delivery methods^9,11,12,14,53^. Previous non-SpCas9 prime editors have suffered from low activity and restrictive PAMs^18–21^. By coupling deep mutational scanning with guide RNA scaffold engineering, we converted a compact yet low-activity SaCas9 prime editor into a highly active set of engineered SaPE variants, generated a chimeric Sa-SauriPE-e2 variant that complements and can surpass SpCas9-based prime editors in coverage of pathogenic genomic variants and in editing efficiency, and developed SaPE AAV vectors with improved manufacturability and *in vivo* performance compared to state-of-the-art SpCas9 prime editor architectures.

Our findings suggest that prime editing is a privileged context for engineering Cas9. Our DMS converged on nucleic-acid-proximal substitutions, and biochemistry showed that SaCas9-e2 mutations increased apparent target DNA affinity without accelerating cleavage—identifying substrate binding, not catalysis, as a principal lever. The same mutations yielded smaller gains in nuclease and base editing, suggesting that target affinity is more critical for prime editing, perhaps due to the much larger number of mechanistic steps that must take place in the editor•target complex for prime editing compared with nuclease or base editing. The mechanistic resistance of prime editing to make off-target edits further obviates a potential cost of tighter DNA binding: SaCas9-e2 demonstrated elevated off-target nuclease and base editing but no detected increase in off-target prime editing except at one off-target site with unusually extensive RTT homology. Thus, DNA engagement-enhancing mutations that may promote unacceptable increases in off-target editing for other modalities can still benefit prime editing. Meanwhile, our SaCas9 guide RNA scaffold engineering efforts converged on a guide RNA variant with increased cellular abundance, enhancing editing efficiency for nuclease, base, and prime editing, providing a modality-agnostic improvement distinct from SaCas9 protein mutations that predominantly benefit prime editing.

While SaPE-e2 requires NNGRR(T) PAMs, the engineered SaSauriPE-e2 chimera’s PAM (NNGG) occurs with identical frequency as SpCas9’s NGG PAM. Interestingly, PAM compatibility alone did not predict relative ortholog performance. Across shared sites, Sa-SauriPE-e2 and SpCas9 prime editing efficiencies were only weakly correlated (ρ=0.40), while nuclease activity strongly predicted relative PE efficiency (ρ=0.83). Sa-SauriPE-e2 therefore unlocks sites poorly served by SpPE, with nuclease activity serving as a rapid assay for selecting the most promising prime editor between Sa-SauriPE-e2 or SpPE at a given target site.

The compact size of SaCas9 confers advantages for prime editor delivery that we anticipate will be important for therapeutic applications. SaPE transgenes are 945 bp smaller than SpPE and thus can be packaged more efficiently into AAV vectors, yielding improved vector genome integrity and higher titers under identical manufacturing conditions. Engineered SaPE achieved higher mean *in vivo* prime editing efficiencies than SpPE at both *Pcsk9* and *Rosa26*, with characterization of the *Pcsk9*-targeting vectors exhibiting improved editor expression compared to SpPE. Although we anticipate that these packaging and expression advantages will be relevant across target sites, the relative *in vivo* editing performance of SaPE and SpPE will likely vary depending on the edit. The reduced coding length further accommodates beneficial components such as the PE7 La domain within a dual-AAV configuration—a combination that is not possible with SpPE vectors. In the future, the combination of size-minimized expression cassettes^54^, compact reverse transcriptases^9^, and further reduction of the SaCas9 coding sequence^55^ may ultimately enable packaging of a complete prime editing system within a single AAV vector, simplifying manufacturing and reducing the risk of potential AAV-associated toxicity by halving the total required dose of virus.

Together, these results provide a roadmap for engineering Cas9 orthologs into highly active prime editors. The engineered SaCas9 prime editors described here substantially outperform previously reported prime editors using alternative Cas9 orthologs; enhance editing across targets, cell types, and delivery modalities; access genomic sites with sequence preferences that are complementary to those of SpCas9-based systems; and support efficient AAV-mediated *in vivo* editing. The approach and insights described here will accelerate the development of additional engineered Cas9 ortholog prime editors, collectively expanding the fraction of the genome amenable to precise editing and broadening the research and therapeutic scope of prime editing.

## Data availability

Plasmids encoding engineered SaCas9 and Sa-SauriCas9 prime editors, base editors, and nucleases will be available from Addgene. The high-throughput sequencing data generated during this study is available on the NCBI Sequence Read Archive under accession code PRJNA1458288. Raw variant read counts, together with the processed DMS function score, are provided in Supplementary Table 1.

## Acknowledgments

This work was supported by the US National Institutes of Health grants R35GM118062 and RM1HG009490, the British Heart Foundation BBCP\100172, and the Howard Hughes Medical Institute. S.E was supported by a Canadian Institutes of Health Research Banting Postdoctoral Fellowship. R.M.C was supported by the National Science Foundation graduate research fellowship. A.G-V. was supported by a Howard Hughes Medical Institute Gilliam fellowship. B.T.B. was supported by the National Institute of General Medical Sciences of the National Institute of Health under Award T32GM139775.

## Author contributions

S.E., E.Z., and R.M.C. contributed equally to this work. S.E. conceived the study. S.E., E.Z., R.M.C., B.H.S., A.G-V., and M.B. designed experiments. S.E., E.Z., R.M.C., J.A.Q., K.O., A.G-V., B.H.S., K.Y.L., M.B., V.S.V., I.P.W., and B.T.B. performed experiments and analyzed data. D.R.L. supervised the research. S.E., R.M.C., and D.R.L. wrote the manuscript.

## Author information

S.E., E.Z., R.M.C., and D.R.L. are inventors of a patent application filed by the Broad Institute on engineered SaCas9, SaPE, and related editing agents. D.R.L. is a co-founder of Beam Therapeutics, Prime Medicine, Pairwise Plants, Editas Medicine, and nChroma Bio, companies that use or deliver genome editing or epigenome-modifying agents. The remaining authors declare no competing interests. Correspondence.

## Methods

### General molecular biology and cloning

DNA amplification was conducted by PCR using Phusion U Green Multiplex PCR Master Mix (ThermoFisher Scientific) or Q5 Hot Start High-Fidelity 2X Master Mix (New England Biolabs). DNA oligonucleotides were obtained from Integrated DNA Technologies. Plasmids expressing epegRNAs were constructed by isothermal assembly using the pU6-pegRNA-GG-acceptor vector (Addgene #132777). The sequences of all epegRNAs, ngRNAs and sgRNAs used in this study are provided in **Supplementary Table 18**. Editor plasmids for mammalian cell experiments were purified using the QIAGEN Plasmid Plus Midi Kit (#12943) and epegRNA plasmids were purified using the QIAGEN Plasmid Plus 96 Miniprep Kit (#16181).

### General mammalian cell culture conditions

HEK293T (ATCC CRL-3216), B16 (CRL-6465) and Neuro-2a (CCL-131) cells were purchased from ATCC. Primary fibroblasts were purchased from the Coriell Institute for Medical Research (GM03348). All cells were cultured and passaged in Dulbecco’s Modified Eagle’s Medium (DMEM) plus GlutaMAX (ThermoFisher Scientific), supplemented with 10% (v/v) fetal bovine serum (Gibco, qualified). All cells were incubated, maintained, and cultured at 37 °C with 5% CO_2_. Cell lines were authenticated by their respective suppliers and tested negative for mycoplasma.

### Generation of the HEK293T prime editing reporter cell line

A 90-bp synthetic target site encoding a premature termination codon was inserted into a lentiviral GFP expression cassette (Addgene #36083). This construct was then further modified to introduce a blasticidin cassette followed by a 2A cassette upstream of the GFP insert. Lentivirus containing this construct was generated and used to transduce HEK293T cells. Cells were selected with 10μg/mL of blasticidin and then single-cell cloned and expanded.

### Arrayed genome-editing experiments

For all experiments performed in HEK293T, B16, Neuro-2a or HEK293T reporter cell lines, cells were seeded at 10,000 cells per well into 96-well plates (Corning) and transfected the following day using Lipofectamine 3000 (Thermo Fisher Scientific). For prime editing experiments, a total of 200 ng of prime editor plasmid, 66 ng of epegRNA plasmid, and, where applicable, 22 ng of ngRNA plasmid were transfected per well. For base editing and nuclease experiments, a total of 200 ng of editor plasmid and 40 ng of sgRNA plasmid were transfected per well. Genomic DNA was collected three days post-transfection by incubation in lysis buffer containing 10 mM Tris-HCl, pH 8.0, 0.05% SDS and 800 units per μL of proteinase K for 1 hour at 37 °C, followed by enzyme inactivation at 80 °C for 30 minutes. The targeted region was then amplified by 26-30 cycles of PCR1 using amplicon-specific primers, barcoded by 6-10 cycles of PCR2, and sequenced on an Illumina MiSeq instrument. Editing outcomes were quantified using CRISPResso2.

### Lentiviral generation

HEK293T cells were co-transfected with the appropriate lentiviral backbone and the packaging plasmids pMD2.G (Addgene #12259) and delta8.2 (Addgene #8455) using Lipofectamine 2000. Virus-containing supernatant was harvested 48 h after transfection, passed through a 0.45-μm filter, and used for transduction immediately.

### General high-throughput lentiviral screening protocol

High-throughput screening oligonucleotide libraries were synthesized by Twist Biosciences as single-stranded oligonucleotide pools. Pools were converted to double-stranded inserts by PCR using Q5 Hot Start High-Fidelity 2X Master Mix (New England Biolabs). The primers used for each library are described in **Supplementary Table 18**. Amplified inserts were assessed by TapeStation analysis (Agilent) to confirm the expected product size and to check for nonspecific amplification products. Double-stranded inserts were cloned into the appropriate lentiviral backbone by isothermal assembly using NEBuilder HiFi DNA Assembly Master Mix (New England Biolabs). Reactions were incubated at 50 °C for 2 hours, pooled, and purified using the QIAquick PCR purification kit following the manufacturer’s protocol. Purified assembly products were electroporated into NEB 10-beta Electrocompetent *E. coli* (New England Biolabs) and inoculated into liquid culture after 30 minutes of outgrowth. After 14 hours, plasmid DNA was isolated using QIAGEN Plasmid Plus kits according to the manufacturer’s instructions.

Lentiviral libraries were produced by transfecting pooled plasmid libraries into HEK293T cells together with lentiviral packaging plasmids using Lipofectamine 2000. Virus-containing supernatant was harvested 48 hours after transfection and passed through a 0.45-μm filter. Target cells were transduced at an intended multiplicity of infection of 0.1 and at a scale sufficient to maintain at least 1,000-fold coverage of each library element among transduced cells. Two days after transduction, cells were selected with 1 μg/mL puromycin for 3 days to enrich for cells carrying integrated library constructs.

For screens involving FACS enrichment of GFP-positive cells, the required sorting depth was estimated from the GFP-positive fraction, the number of library elements and predicted mean editing efficiency. A representative gating strategy is shown in **Supplementary Figure 7.** Specifically, the GFP-positive percentage was multiplied by the library size and the predicted fraction of edited cells and sorting was performed to obtain at least 1,000-fold coverage of that effective positive population. Sorted or bulk cell populations were pelleted and flash frozen on dry ice. Genomic DNA was extracted using either QIAGEN QIAamp DNA Micro kits or QIAGEN QIAamp DNA Mini kits depending on the number of cells recovered.

For each biological replicate, all recovered genomic DNA was used as input for an initial PCR amplification with Q5 Hot Start High-Fidelity 2X Master Mix (New England Biolabs). This PCR amplified the integrated lentiviral cassette and appended sequencing adapter sequences, with no more than 5 μg of genomic DNA included per 50 μL reaction. Screen-specific primers are listed in **Supplementary Table 18**. First-round PCR products were purified using the QIAGEN QIAquick PCR purification kit, and 1.5 μL of purified product was used as input for a second PCR to add sample-specific indices and flow-cell adapter sequences. Final amplicons were purified using Ampure XP beads (Beckman Coulter), assessed by TapeStation analysis, and quantified by Qubit before sequencing on an Illumina MiSeq or Element Biosciences AVITI instrument.

### Flow cytometry

Cells were dissociated with trypsin, resuspended in medium supplemented with 10% FBS, and passed through a 45-μm cell strainer before flow cytometry analysis or FACS. Flow cytometry was performed at the Broad Institute Flow Cytometry Core using a CytoFLEX LX Flow Cytometer (Beckman Coulter, C06779) and CytExpert Acquisition and Analysis Software v2.4. Cell sorting was carried out on a Sony MA900 Cell Sorter (Sony Biotechnology). Sorted cells were collected directly into medium and subsequently pelleted by centrifugation.

### Deep mutational scanning library construction

The SaCas9 coding sequence within the prime editor (SaPE) was divided into 13 contiguous fragments of approximately 260 bp. For each fragment, custom scripts were used to design oligonucleotide pools encoding all possible single–amino acid substitutions at each codon using NNK degeneracy. Oligonucleotides were synthesized by Twist Bioscience and amplified by PCR. Each mutagenized fragment was individually cloned into a lentiviral SaPE expression construct containing a 2A-linked puromycin resistance cassette (SaPE–2A–Puro). Library composition and diversity were confirmed by next-generation sequencing prior to downstream screening.

### Sequencing and analysis of deep mutational scanning screens

The SaPE deep mutational scan was performed as a series of separate screens, each assessing amino acid substitutions across one of 13 segments of approximately 260 bp. Prime editing reporter HEK293T cells were transduced with one of 13 libraries and then seeded at 7,000,000 cells per 150-mm² plate. The following day, cells were transfected with 30 μg of epegRNA plasmid and 10 μg of ngRNA plasmid to effectuate editing of the GFP reporter. Three days post-transfection GFP-positive and bulk cell populations were collected and genomic DNA was isolated using either the QIAGEN QIAamp Micro kit or the QIAGEN QIAamp Blood Maxi kit following the manufacturer’s instructions. For each population, the mutagenized region of the integrated SaPE cassette was PCR-amplified and sequenced on an Element Biosciences AVITI instrument, and the frequency of each amino acid substitution was quantified. Variant enrichment was calculated by dividing the read frequency of each substitution in the GFP-positive population by its read frequency in the bulk population. A function score was then calculated by normalizing each variant’s enrichment to the mean enrichment of synonymous variants within the same library.

### Iterative engineering of SaPE

Seventeen high-scoring amino acid substitutions were selected from the SaPE DMS for individual validation, giving preference to positions at which multiple substitutions showed elevated function scores relative to the synonymous baseline. Each substitution was introduced into the SaPE architecture and evaluated in the HEK293T GFP reporter assay using the canonical epegRNA scaffold, with activity measured as the percentage of GFP-positive cells. Validated substitutions were combined iteratively, with measured reporter activity guiding subsequent designs. Pairwise testing informed the selection of 12 substitutions for triple-mutant testing. The recurrence of N930Y and K1028E in high-activity combinations motivated their prioritization in subsequent four-mutation designs. A1021N was additionally incorporated into five- and six-mutation designs based on its presence in high-performing earlier combinations. Ten high-activity protein variants, designated SaPE-e1 to SaPE-e10, were advanced for characterization at endogenous loci.

### Recombinant protein expression and purification

SaCas9 endonuclease vectors bearing a C-terminal 8xHis-tag were transformed into chemically competent E. coli BL21 Star (DE3) expression host (ThermoFisher, C601003). Following kanamycin (Kan) selection on agar plates (50 µg/mL Kan), single colonies were cultured in 10 mL of 2xYT media and grown at 37 °C overnight with continuous shaking at 220 rpm. These cultures were then inoculated 1:100 in 1 L cultures of 2xYT media containing Kan and grown at 37 °C to OD_600_=0.6 then induced with 0.8% (w/v) L-rhamnose. Protein was expressed for 24 hours at 16 °C with continuous shaking at 220 rpm then pelleted by centrifugation at 5,000 xg, 4 °C for 25 minutes. Overexpressed pellets were then flash-frozen in liquid nitrogen and stored at -80 °C. SaCas9 endonuclease variants were purified as described previously^56^. Briefly, pellets were thawed on ice then resuspended in 35 mL lysis buffer containing EDTA-free protease inhibitors (Roche). Cells were kept on ice and lysed via sonication (5 s on, 20 s off, 35% A, 6 pulses) then centrifuged at 15,000 g, 4 °C for 25 minutes. Lysate was further clarified by 0.45 µm syringe filtration. Clarified lysate was then loaded onto 2 mL pre-equilibrated Ni-NTA resin (ThermoFisher Scientific; 88222) and batch incubated at 4 °C for 1 hour. Following incubation, the resin was added to a gravity filter and bound protein was washed by addition of 8 x 10 mL His wash buffer, then eluted with 3 x 5 mL His elution buffer. Protein was then concentrated with 15 mL Amicon 100 kDa MWCO filters (Sigma; UFC910008) by centrifugation at 3,500 xg, 4 °C for 25 minutes. The retentate was then diluted 1:10 in SCX buffer A and loaded onto a pre-equibilibrated 5 mL HiTrap SP HP cation exchange chromatography column (Cytiva; 17115101) and eluted over a 0-100% SCX buffer B gradient over 10 column volumes at a flow rate of 2 mL/min. Fractions containing purified SaCas9 nuclease were pooled, buffer exchanged in SaCas9 storage buffer, concentrated, and quantified by Bradford assay.

Buffers used are as follows:

Lysis: 20 mM HEPES, 300 mM NaCl, 25 mM imidazole, pH 7.5

His wash: 20 mM HEPES, 300 mM NaCl, 60 mM imidazole, pH 7.5

His elution: 20 mM HEPES, 300 mM NaCl, 250 mM imidazole, pH 7.5

SCX A: 20 mM HEPES, 100 mM KCl, 10 mM MgCl_2_, pH 7.5

SCX B: 20 mM HEPES, 1 M KCl, 10 mM MgCl_2_, pH 7.5

SaCas9 storage: 20 mM HEPES, 150 mM NaCl, 10 mM MgCl_2_, 1 mM DTT, 5% glycerol, pH 7.5

### Endonuclease activity assay

Nuclease activity was assessed as described previously^38^. Briefly, AlexaFluor647 dsDNA substrates were generated by mixing 5’ labeled AlexaFluor647 non-targeting strand (IDT) with an unlabeled complementary strand (IDT) at a molar ratio of 1:1 for a final concentration of 10 µM in water. Strands were annealed by incubating at 95 °C for 5 mins and slowly cooling to 23 °C. The cognate 3’ labeled Iowa Black RQ quencher primers (IDT) and synthetic guide RNAs (IDT) were reconstituted in water at a final concentration of 10 µM. SpCas9 (NEB; M0386T) or purified SaCas9 variants were incubated on ice 5 mins with their cognate guide RNA at a molar ratio of 1.0:1.2 Cas9:guide RNA for a final concentration of 1 µM in activity buffer (20 mM Tris, 150 mM NaCl, 10 mM MgCl_2_, pH 7.5). Then, 2X Cas9:guide RNA working stocks were prepared in activity buffer at the following doses: 100, 50, 20, 10, 5, 2, 1, 0 nM and 25 µL was aliquoted in triplicate into a black, clear flat-bottom 384-well plate. 2X fluorophore-labeled dsDNA and quencher were premixed in activity buffer at a 1:5 substrate:quencher ratio for a final concentration of 2 nM substrate, 10 nM quencher. Kinetic curves were monitored by measuring AlexaFluor 647 fluorescence at 37 °C for 2.5 hours using a Tecan Spark plate reader. Initial rates were computed by linear regression of the first 30-40 mins. Kinetic parameters were extracted by fitting to the Hill equation using a non-linear least squares regression. Pairwise statistical comparisons of kinetic parameters between Cas9 variants were performed using two-tailed Z-tests.

### Sequencing and analysis of epegRNA scaffold mutagenesis screens

Cells transduced with the mutagenized epegRNA scaffold lentiviral library were seeded at 7,000,000 cells per 150-mm² plate and transfected the following day with 40 μg of canonical SaPE plasmid. Three days post-transfection, a GFP-positive population was sorted and a bulk cell population was collected. Genomic DNA was then extracted using either the QIAGEN QIAamp micro kit or the QIAGEN QIAamp DNA Blood Maxi kit following the manufacturer’s instructions. The integrated mutagenized epegRNA scaffold sequence was amplified from both the GFP-enriched and bulk cell populations by PCR and sequenced using an Element Biosciences AVITI instrument. The relative read frequency of each mutant epegRNA scaffold sequence was quantified in each population and variant enrichment was calculated by dividing the read frequency of each library member in the GFP-positive population by its read frequency in the bulk population. A function score for each variant was calculated by normalizing each library member’s enrichment to the mean enrichment of the canonical epegRNA scaffold sequence within the library.

### RT-qPCR of epegRNA scaffold variants and AAV transgene expression

Expression of SaCas9 epegRNA scaffold variants and AAV transgenes were assessed by RT-qPCR. For epegRNA quantification, 15,000 wild-type HEK293T cells were plated per well in a 96 well plate. 24 hours later, cells were transfected with 66 ng of plasmids encoding GFP reporter-targeted epegRNAs with wild-type or engineered epegRNA scaffold variants alongside 200 ng canonical SaPE plasmid using Lipofectamine 3000. Two days post-transfection, total RNA was extracted using the Zymo Quick-RNA 96 Kit (Zymo #R1052) with on-column DNase treatment according to the manufacturer’s instructions. RT-qPCR was performed to quantify epegRNA and U6 snRNA as an internal reference (IDT, sequences in **Supplementary Table 18**) using the NEB Luna Universal One-Step RT-qPCR Kit (NEB #E3005L) on a QuantStudio 7 Flex 384 Real-Time PCR machine (ThermoFisher). In brief, RT-qPCRs were performed in 10 µL volumes using 10-20 ng total RNA (quantified by Stunner, Unchained Labs) and 400 nM each primer with cycling conditions per the manufacturer’s instructions. Melt curve analysis confirmed single amplicons. A control lacking reverse transcriptase was performed on a representative sample and yielded Ct value ≥10 cycles greater than the corresponding +RT reactions, indicating negligible contribution of residual plasmid and genomic DNA to the measured signal. Two technical replicates were taken for each of three wells per condition. Fold change in expression for each epegRNA scaffold variant relative to the canonical epegRNA scaffold was calculated using the ΔΔCt method using U6 snRNA as the internal reference.

RT-qPCR of AAV transgene expression was performed on RNA extracted from AAV-treated mouse tissue three-weeks post injection isolated with Qiagen AllPrep Mini (Qiagen #80204). To ensure full removal of AAV genomes, RNA was treated using the DNA-free DNA removal kit (ThermoFisher #AM1906) using the rigorous DNA removal protocol, followed by purification using Zymo Quick-RNA 96 Kit with further on-column DNase treatment according to the manufacturer’s instructions. RT-qPCR was performed as described above using NEB Luna Universal One-Step RT-qPCR with primers against NpuN, NpuC, and *Gapdh* (**Supplementary Table 18**). Melting curve analysis confirmed single amplicons and a control lacking reverse transcriptase was performed on a representative sample, yielding a Ct value ≥10 cycles greater than the corresponding +RT reactions, indicating successful removal of residual AAV genomes. Three technical replicates were performed per sample, and fold-changes were calculated using the ΔΔCt method with *Gapdh* as the internal reference.

### Iterative engineering of the SaCas9 scaffold sequence

Six epegRNA scaffold variants with elevated function scores in the pooled scaffold-mutagenesis screen were selected for individual validation. Each variant was evaluated by plasmid transfection in the HEK293T GFP reporter cell line using canonical SaPE, allowing scaffold effects to be assessed independently of protein engineering. Following individual validation, the selected changes were tested in all sequence-compatible combinations in the same reporter assay. The combination hp4 TA>AT + hp6 AT>CG + hp19 GC>AT was selected as the engineered epegRNA scaffold because it produced the highest mean reporter activity among the tested configurations. The tested scaffold variants, combinations and reporter activities are provided in **Supplementary Table 5**.

### PAM profiling with HT-PAMDA

HT-PAMDA profiling was performed as previously described^37^. Briefly, an HT-PAMDA substrate library containing a HEK3 spacer followed by a randomized 6N PAM sequence was ordered from Twist Biosciences and cloned into the pU6-pegRNA-GG-acceptor vector (Addgene #132777). The resulting plasmid library was linearized with BamHI (New England BioLabs). GFP-tagged SaCas9 or SaCas9-e2 expression vectors were transfected into HEK293T cells, and protein lysates were collected 48 hours after transfection. Each enzyme-containing lysate was complexed with an in vitro–transcribed HEK3-targeting sgRNA, and the resulting RNP was incubated with the linearized HT-PAMDA substrate library. Reactions were sampled 1, 8 and 32 minutes after substrate addition. The remaining substrate library was PCR-amplified and sequenced on an Element Biosciences AVITI instrument. Sequencing reads were then used to quantify PAM depletion kinetics for each enzyme across the sampled timepoints.

### Sequencing and analysis of lentiviral self-targeting editing screens

For self-targeting genome editing screens, transduced and selected cell populations were seeded at 7,000,000 cells per 150-mm² plate and transfected the following day with 40 μg of plasmid containing the appropriate editor. Transfected cells were collected 3 days post-transfection and genomic DNA was extracted using the QIAGEN QIAamp DNA Blood Maxi kit following the manufacturer’s instructions. The integrated lentiviral cassette was then amplified and sequenced using an Element Biosciences AVITI instrument. Sequencing reads were initially demultiplexed into individual fastq files by aligning each read to its corresponding member of the self-targeting library using bowtie2^57^. Next, each individual fastq file was trimmed to only include the full-length synthetic target site and editing outcomes were quantified using CRISPResso2.

### eVLP production and purification

SaPE-eVLPs were produced as previously described^53,58^. In short, 293T Gesicle producer cells were seeded at a density of 5 x106 cells in a total volume of 10 ml DMEM + 10% FBS medium per T75 culture flask. 18-24 hours after seeding, the producer cells were transfected with following mix of plasmids: VSV-G (1046 ng), MMLV Gag-Pol (436 ng), Gag-COM-Pol (5278 ng), Gag-P3-Pol (693 ng), COM-epegRNA with engineered SaCas9 epegRNA scaffold (2476 ng) and P4-SaPE in PE7 configuration (526 ng) using jetPRIME transfection reagent (Polyplus, 101000001) according to manufacturer’s instructions. 40-48 h post transfection, the supernatant was collected, cell debris was pelleted down through 5 min centrifugation at 500 g and purified through a 0.45-µm polyvinylidene difluoride (PVDF) filter (Sigma 12-35-22-00). After purification, eVLPs were concentrated using 5x PEG-it Virus Precipitation Solution (System Biosciences, LV825A-1). eVLPs were left overnight in an upright position at 4 °C followed by centrifugation at 1,500 g for 30 min at 4 °C. The eVLP pellet was carefully resuspended in 100µl opti-MEM (Life Technologies; 31985070) and immediately used for transduction.

### eVLP transduction in cultured cells and genomic DNA collection

HEK293T cells were seeded at 10.000 cells per well in a 96-well plate (Corning) and 100µl of DMEM + 10% FBS media. 24 h post seeding, 20µl of eVLPs were added. For patient fibroblasts, 10.000 cells were spun down and supernatant was aspirated. The pellet was subsequently resuspended in 100µl eVLP solution and incubated at room temperature for 20 minutes before seeding in a 96-well plate containing 100 µl of prewarmed (37 °C) DMEM + 10% FBS medium. Both HEK293T cells and patient fibroblasts were lysed 72 h post transduction by aspirating all medium, adding 50 µl of lysis buffer (10mM Tris-HCl pH 8.0, 0.05% SDS and 25 µg/mL proteinase K) and incubating at 37 °C for 60 min. To inactivate proteinase K, crude lysate was transferred to PCR plates and incubated at 80 °C for 30 min on a thermocycler. The inactivated, crude lysate was directly used for sequencing analysis.

### AAV production and purification

AAV was produced in HEK293T clone 17 cells (ATCC CRL-11268) cultured in DMEM plus GlutaMAX (Thermo Fisher Scientific) supplemented with 10% heat-inactivated FBS and no antibiotics. Cells were maintained in 150-mm² dishes (Thermo Fisher Scientific) and seeded one day before transfection at 18 million cells per plate. The next day, each plate was transfected with 5.7 μg AAV genome plasmid, 11.4 μg pHelper plasmid (Clontech), and 22.8 μg rep-cap plasmid using polyethyleneimine transfection reagent (PEI MAX, Polysciences).

Three days after transfection, cells were detached by scraping and pelleted at 3,000 g for 10 minutes. The culture medium was collected separately and mixed with PEG 8000 (Sigma-Aldrich) and NaCl to final concentrations of 8% PEG and 500 mM NaCl, then incubated on ice for 2 hours. Cell pellets were resuspended in 500 μL per plate of hypertonic lysis buffer containing 40 mM Tris base, 500 mM NaCl, 2 mM MgCl₂ and 100 U/mL salt-active nuclease (ArcticZymes), and incubated at 37 °C for 1 hour. The PEG-treated medium fraction was centrifuged at 3,000 g for 30 minutes, and the resulting pellet was resuspended in 500 μL per plate of the same hypertonic lysis buffer and combined with the cell lysate.

The combined lysate was loaded into Beckman Coulter Quick-Seal tubes using 16-gauge, 5-inch needles (Air-Tite N165) onto a discontinuous iodixanol gradient. Gradients were prepared with sequential floating layers consisting of 9 mL of 15% iodixanol in 500 mM NaCl and 1× phosphate-buffered saline-MK, 6 mL of 25% iodixanol in 1× phosphate-buffered saline-MK, and 5 ml each of 40% and 60% iodixanol in 1× phosphate-buffered saline-MK. Phosphate-buffered saline-MK consisted of 1× PBS supplemented with 1 mM MgCl₂ and 2.5 mM KCl. Phenol red was included at 1 μg/mL in the 15%, 25% and 60% iodixanol layers to aid visualization.

Gradients were ultracentrifuged in a fixed-angle Ti 70 rotor using an Optima XPN-100 Ultracentrifuge (Beckman Coulter) at 68,000 rpm for 1 hour at 18 °C. Following centrifugation, 3 mL of the virus-containing fraction was collected from the 40–60% iodixanol interface using an 18-gauge needle. The recovered virus was buffer-exchanged into cold PBS containing 0.001% F-68 and concentrated using a PES 100-kDa MWCO column (Thermo Fisher Scientific). The final AAV preparation was sterile-filtered through a 0.22-μm filter, quantified by qPCR using the AAVpro Titration Kit version 2 (Clontech), and stored at 4 °C until use.

### In vivo delivery of prime editing reagents

Microinjection needles were generated from PCR micropipettes (Drummond Scientific Company, 5-000-1001-X10) using a Sutter P1000 micropipette puller to produce tips approximately 100 μm in diameter. The injection mixture was prepared in 0.9% NaCl (Covetrus, 061758) in a final volume of 4 µL and contained 3×10^10^ vg of each AAV vector encoding each half of the split prime editor, and 0.1 μL of Fast Green (Sigma-Aldrich). A total of 4 μL of the prepared solution was front-loaded into each micropipette before injection.

Neonatal mice were anesthetized by hypothermia on ice. For intracerebroventricular delivery, 2 μL of injection mixture was administered into each lateral ventricle. Successful delivery was confirmed by transillumination of the head and visualization of Fast Green dye dispersion. Litters were randomized to receive the indicated AAV compositions. Male and female mice were included in all *in vivo* experimental conditions and were distributed across groups as evenly as possible. Sample sizes were not determined by a priori statistical power calculations.

Mice used in this study were sacrificed three weeks post-injection by CO_2_ asphyxiation and unperfused tissues were immediately dissected. Dissected tissues were immediately frozen in liquid nitrogen followed by genomic DNA extraction using the QIAGEN Blood and Tissue kit according to the manufacturer’s protocol.

### Mass spectrometry of mouse cortexes treated with prime editor AAVs

#### Protein extraction

Mouse cortexes were homogenized in PBS within hard tissue grinding reinforced tubes (Revvity Health Sciences Inc; 50-280-9148) at 25 Hz for 2 min using the QIAGEN TissueLyser II. Homogenized tissues were sonicated at 10% power for 3 pulses, 5s on and 60s off. Lysates were then centrifuged at 14,000 rpm for 10 min, and the supernatant was collected

#### Proteome digestion for LC-MS/MS

50 µL of desired lysate supernatant was normalized to 1.0 mg/mL protein content in PBS containing EDTA-free protease inhibitors (Roche; 11836170001) via bicinchoninic acid assay (Thermo Fisher Scientific; 23250). To 50 µL of normalized lysate supernatant was added 0.5 µL of 1.0 mg/mL BSA (Thermo Fisher Scientific). A solution of 8 M urea was prepared in PBS, and proteins were unfolded by addition of 150 µL of 8 M urea/PBS for a final concentration of 2 M. Samples were incubated with 10 µL of 110 mM TCEP at 65 °C for 20 minutes. Then, 10 µL of 400 mM iodoacetamide was added and incubated at 37 °C for 30 minutes in the dark with agitation. Samples were quenched by addition of 1100 µL of 50 mM ammonium bicarbonate for a final concentration of 1 M urea. Trypsin/LysC solution (4 µL of a solution of 20 µg lyophilized Trypsin/LysC reconstituted in 40 µL Trypsin/LysC buffer) (Promega; V5073) was added and incubated at 37 °C overnight while rotating. The following day, samples were acidified to 0.1% TFA (v/v) and desalted using Zeba™ Spin Desalting Columns (Thermo Fisher Scientific; 89882) according to manufacturer’s protocol. Peptides were quantified using Pierce fluorometric assay kit (Thermo Fisher Scientific; 23290), and 10 µg aliquots were dried *in vacuo* for storage.

#### LC-MS/MS data collection

Peptides were analyzed on an Orbitrap Eclipse Tribid Mass Spectrometer (Thermo Fisher Scientific; FSN04-10000). Peptides were reconstituted in LC-MS grade H_2_O + 0.1% FA (v/v) via bath sonication for 5 minutes for a final peptide concentration of 200 ng/µL. Approximately 1 µg of peptide was injected and separated via liquid chromatography using a VanquishNeo UHPLC (Thermo Fisher Scientific; VN-S10-A-01) in Trap-and-Elute configuration using a PepMap Neo (5 µM x 300 µM x 5 mm) trap (Thermo Fisher Scientific; 174500) and an Aurora Frontier 60 cm x 75 µm C18 analytical column (IonOpticks; AUR3-60075C18) operating at a 300 nL/min flow rate at a column temperature of 50 °C. Peptides were eluted over a 90 minute gradient with buffer A as 100% H_2_O + 0.1% FA and buffer B as H_2_O + 0.1% FA MeCN with the following steps: 0-5% B for 1 min, 5-25% for 51 min, 25-40% for 16 mins, 40-60% for 10 min, 60-95% for 2 min, and 95% for 10 min. Data were collected in positive-ion mode using data-independent acquisition mode with a default charge state of +2. MS1 was operated at 120,000 mass resolution, Standard AGC target, charge state of +2-6, 45 ms maximum injection time, at a scan range of 350-1400 m/z. MS2 scans were operated at a precursor mass range of 380-980 m/z with 8 m/z isolation windows and 1 m/z window overlaps for a total of 75 DIA windows. The HCD was set to 30% at 30,000 mass resolution, with 300% AGC target, and 84 ms maximum injection time. Nanospray voltage was set at 2.10 kV and heated capillary temperature at 275°C.

#### Fragpipe analysis

All samples were analyzed using Fragpipe v24.0, MSFragger v4.1.1, DIA-NN v1.8.2 Beta 8, and Python v3.11.11. Raw files were directly ported into the Fragpipe GUI under ‘Workflow.’ Proteomes were directly downloaded from Uniprot database (mouse; UP000000589) with exogenous protein sequences included under spike-ins and 50% decoy sequences. The default DIA_SpecLib_Quant workflow was used with the following modifications.

#### MSFragger

Protein digestion was set to enzyme 1: Trypsin/LysC with missed cleavages = 2. Variable modifications included oxidation (M, +15.9949, max occurrences 3), *N*-terminal acetylation ([^, +42.0106, max occurrences 1). Fixed modifications included carbamidomethyl modification (C, +57.021465).

#### Validation

Run validation tools was enabled. Run MSBooster, predict RT, predict spectra was enabled. Run PSM validation and run Percolator was enabled. Run ProteinProphet was enabled. Generate reports, generate peptide-level summary, and generate protein-level summary was enabled.

#### Quant (DIA-NN)

Quantify with DIA-NN was enabled with the following command line commands: --min-pr-mz 380 --max-pr-mz 1000 --missed-cleavages 2 Both peptide and modified peptide-level reports were enabled. After running the search, statistical significance and log_2_ ratios were calculated using the median-normalized MS2 precursor ion intensities outputted by DIA-NN using a limma statistical model in R.

Three technical MS replicates were performed per sample. Raw MS datafiles are available on the MassIVE repository (https://massive.ucsd.edu/) under **identifier MSV000103740**.

---

**Extended Data Figure 1.**
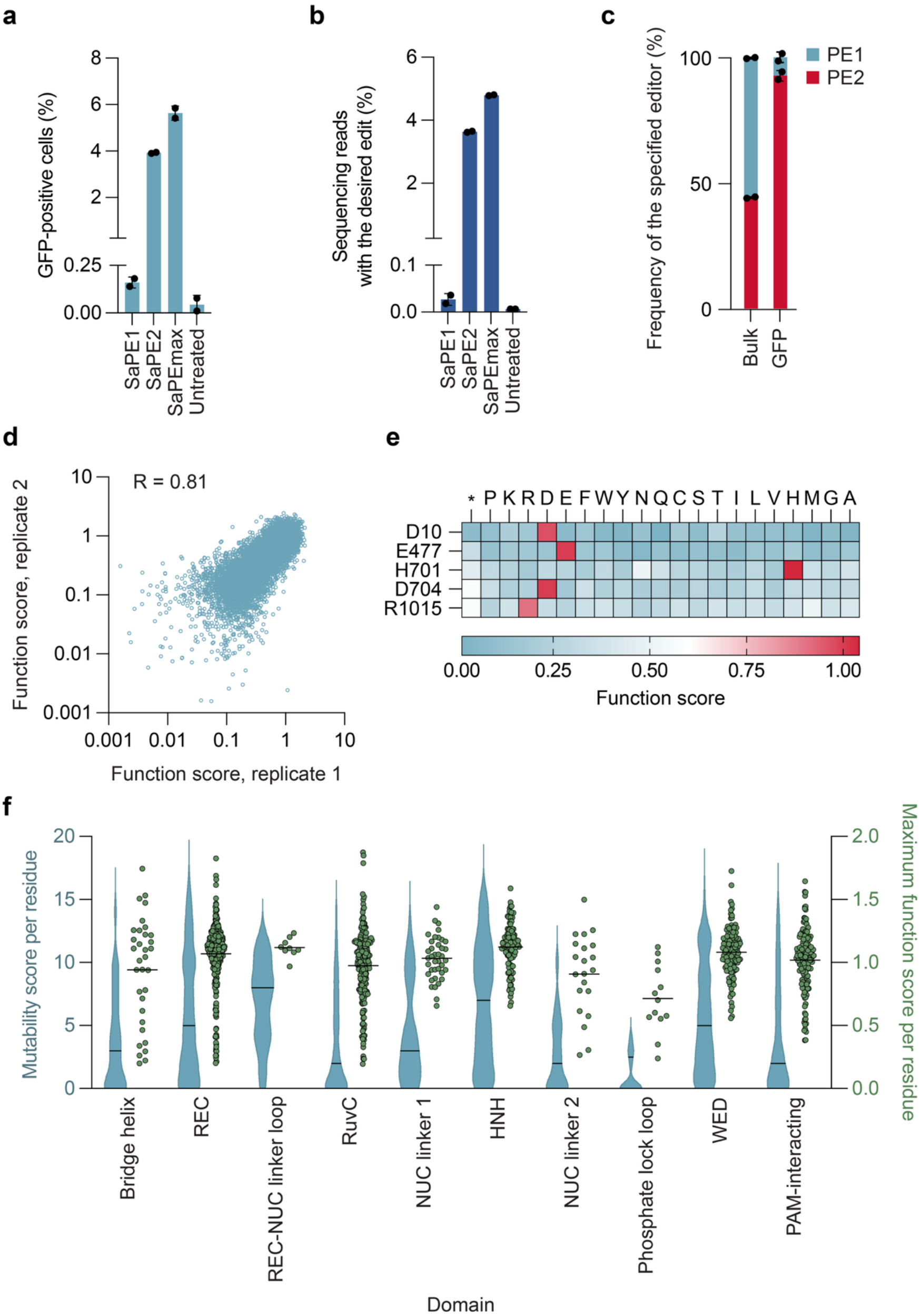
Sequence function mapping of an SaCas9-based prime editor. (**a**) GFP+ cell percentages achieved by prime editing of the reporter locus in HEK293T cells using different reverse transcriptase variants. Data are plotted as the mean±SD of n=2 independent biological replicates. (**b**) Sequencing of the reporter locus in HEK293T cells after prime editing using different reverse transcriptase variants. Data are plotted as the mean±SD of n=2 independent biological replicates. (**c**) Relative enrichment of two reverse transcriptase variants following GFP enrichment. (**d**) Correlation of the measured function score across two replicates of each variant queried as part of the deep mutational scan of SaPE. (**e**) Function score of each possible mutation at residues known to effectuate non-target strand cleavage. (**f**) Mutability scores (left Y-axis, blue) and maximum function scores (right Y-axis, green), respectively represent mutation tolerance and maximal improvement offered by any mutation, grouped by domain of the SaCas9 protein within SaPE. Horizontal bars indicate the median.

**Extended Data Figure 2.**
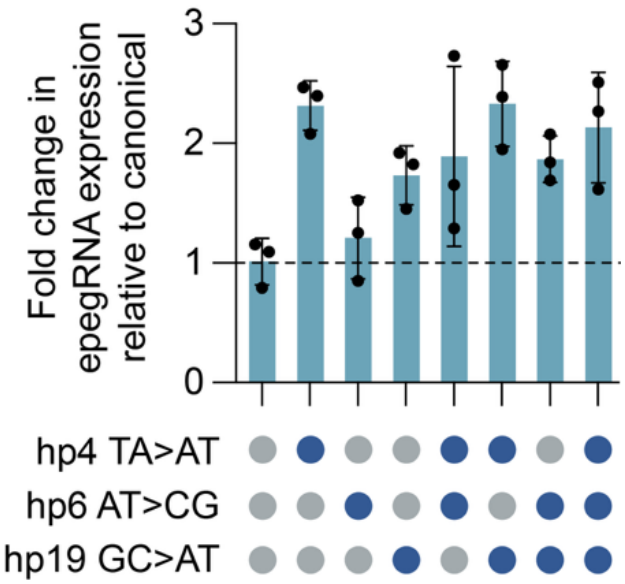
Abundance of SaCas9 epegRNA variants in HEK293T cells. HEK293T cells were co-transfected with plasmids encoding canonical SaPE and epegRNAs containing the indicated scaffold modifications. epegRNA abundance was measured by RT-qPCR two days after transfection. Bars represent the fold change in expression of SaCas9 epegRNA scaffold variants. Data are plotted as the mean±SD of n=3 independent biological replicates.

**Extended Data Figure 3.**
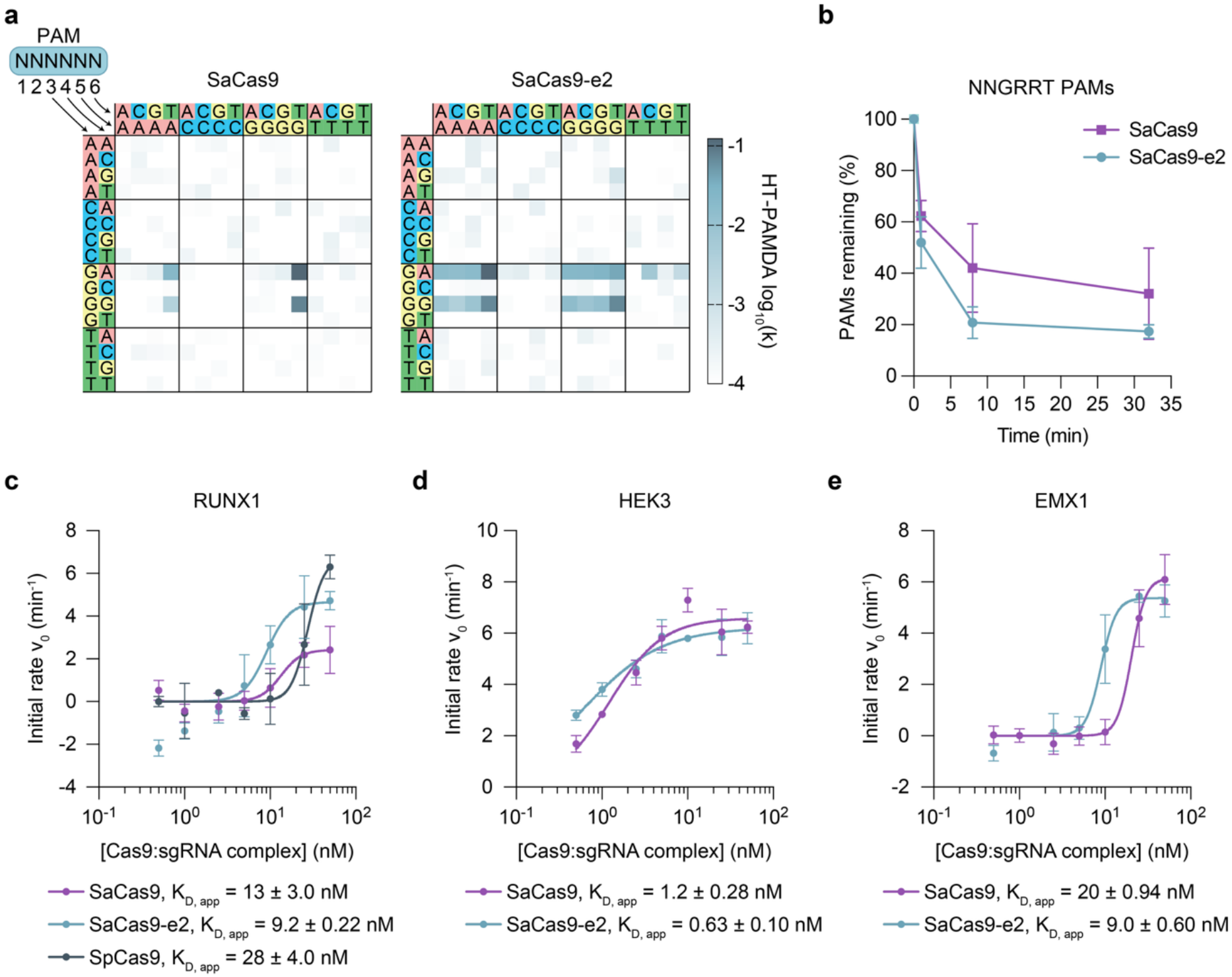
Biochemical characterization of an engineered SaPE variant. (**a**) Heatmaps illustrating the HT-PAMDA depletion rates of wild-type SaCas9, left, and engineered SaCas9-e2, right. (**b**) Depletion of NNGRRT-containing PAMs over time in the HT-PAMDA assay. (**c**) Pseudo-first-order kinetic analysis of wild-type SaCas9, SaCas9-e2 and SpCas9 at the *RUNX1* locus. (**d**) Pseudo-first-order kinetic analysis of wild-type SaCas9 and SaCas9-e2 at the *HEK3* locus. (**e**) Pseudo-first-order kinetic analysis of wild-type SaCas9 and SaCas9-e2 at the *EMX1* locus.

**Extended Data Figure 4.**
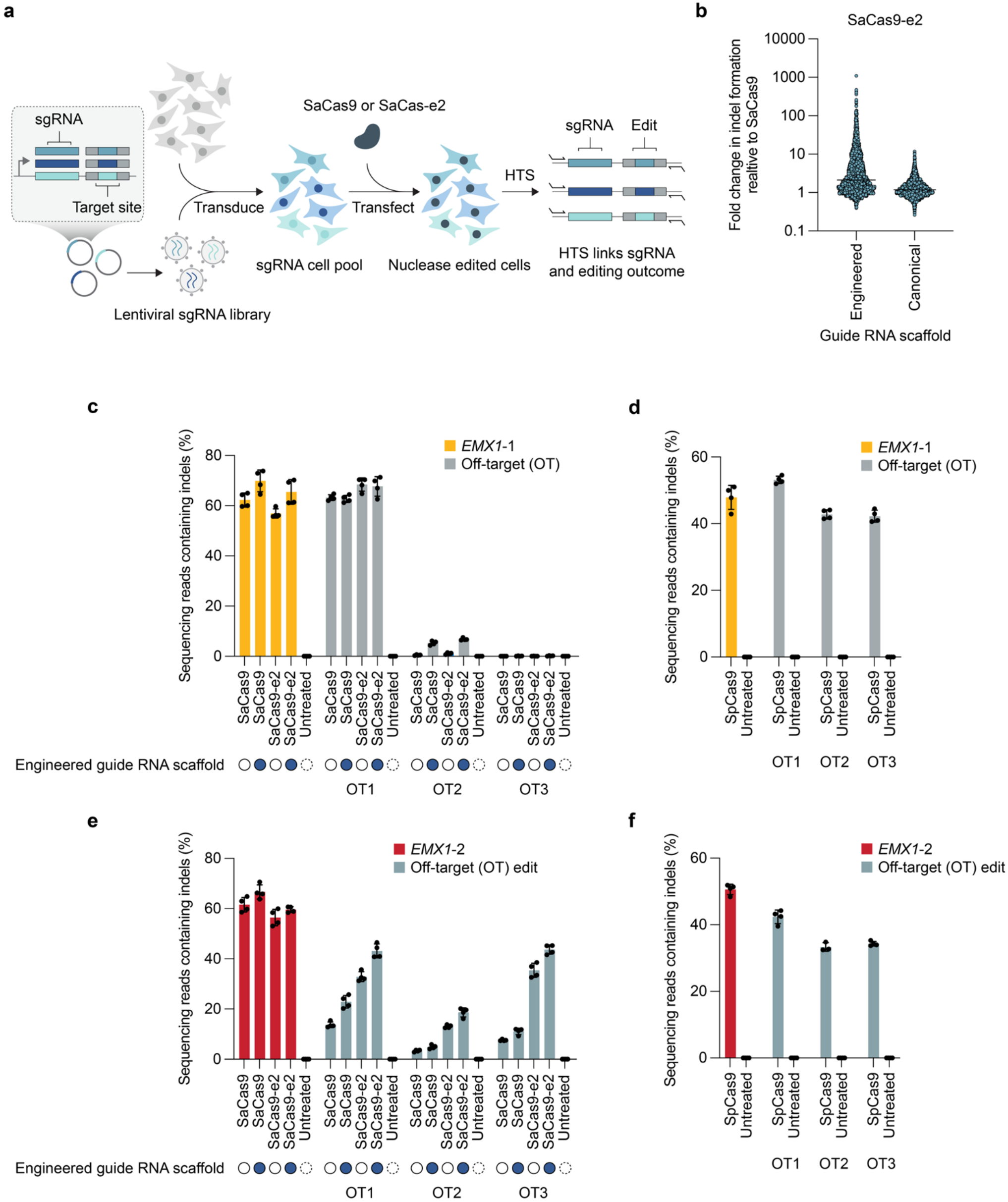
Characterization of an engineered SaCas9 as a nuclease. (**a**) Schematic illustrating the lentiviral self-targeting screen used to assay nuclease activity. (**b**) Fold change in indel formation of SaCas9-e2 relative to wild-type SaCas9 when using the engineered guide RNA scaffold, left, and the canonical guide RNA scaffold, right. Horizontal bars indicate the mean. (**c**) Indel formation at the target *EMX1-1* site and three off-target sites after delivery of SaCas9 or SaCas9-e2 with either the wild-type or engineered guide RNA scaffold. (**d**). Indel formation at the target *EMX1-1* site and three off-target sites after delivery of SpCas9. (**e**) Indel formation at the target *EMX1-2* site and three off-target sites after delivery of SaCas9 or SaCas9-e2 with either the wild-type or engineered guide RNA scaffold. (**f**) Indel formation at the target *EMX1-2* site and three off-target sites after delivery of SpCas9. Data are plotted as the mean±SD of n=3 independent biological replicates.

**Extended Data Figure 5.**
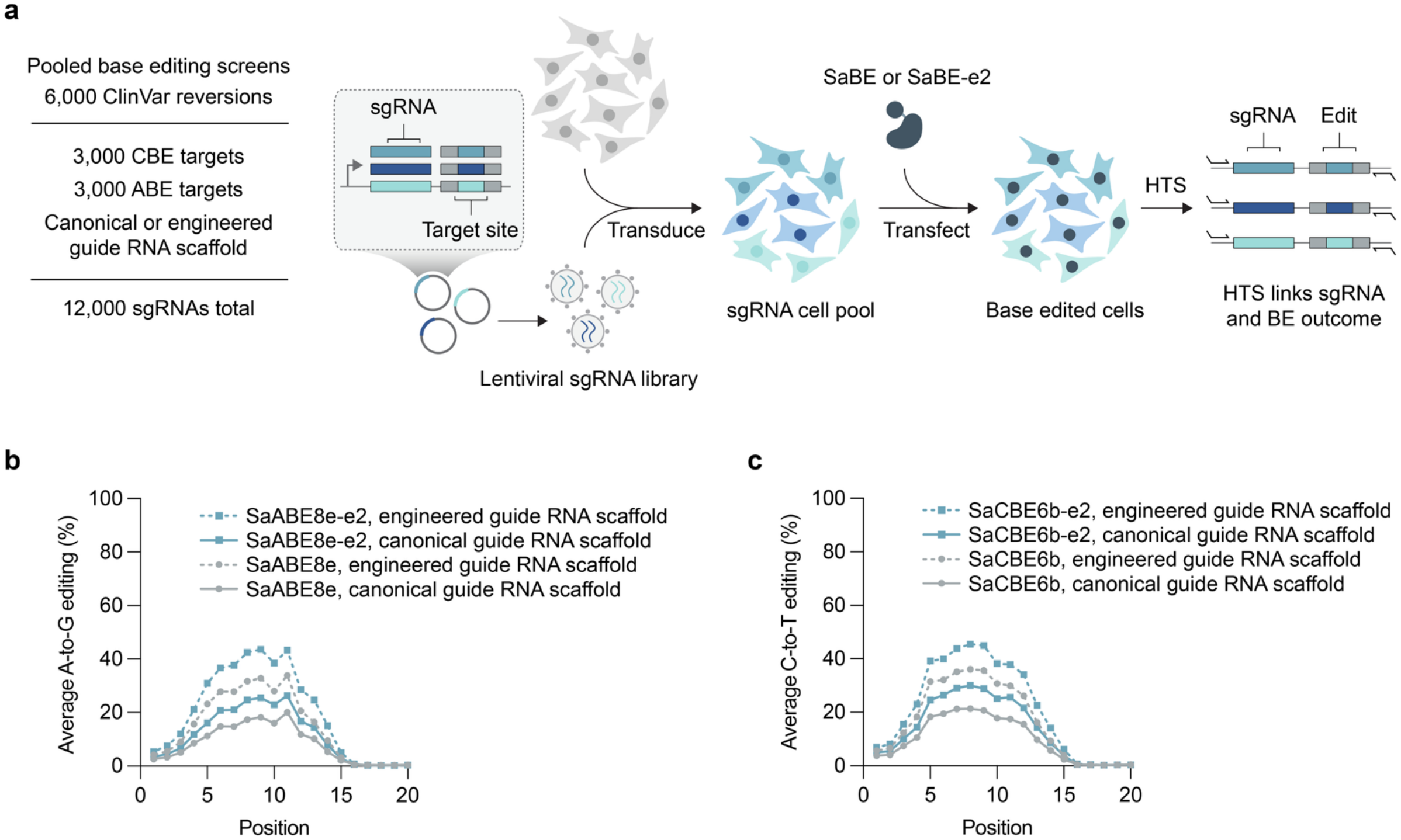
Characterization of an engineered SaCas9 domain in base editors. (**a**) Schematic illustrating the lentiviral self-targeting screen used to assay base editing activity. (**b**) Average A-to-G editing across the 3,000 ABE targets. (**c**) Average C-to-T editing across the 3,000 CBE targets.

**Extended Data Figure 6.**
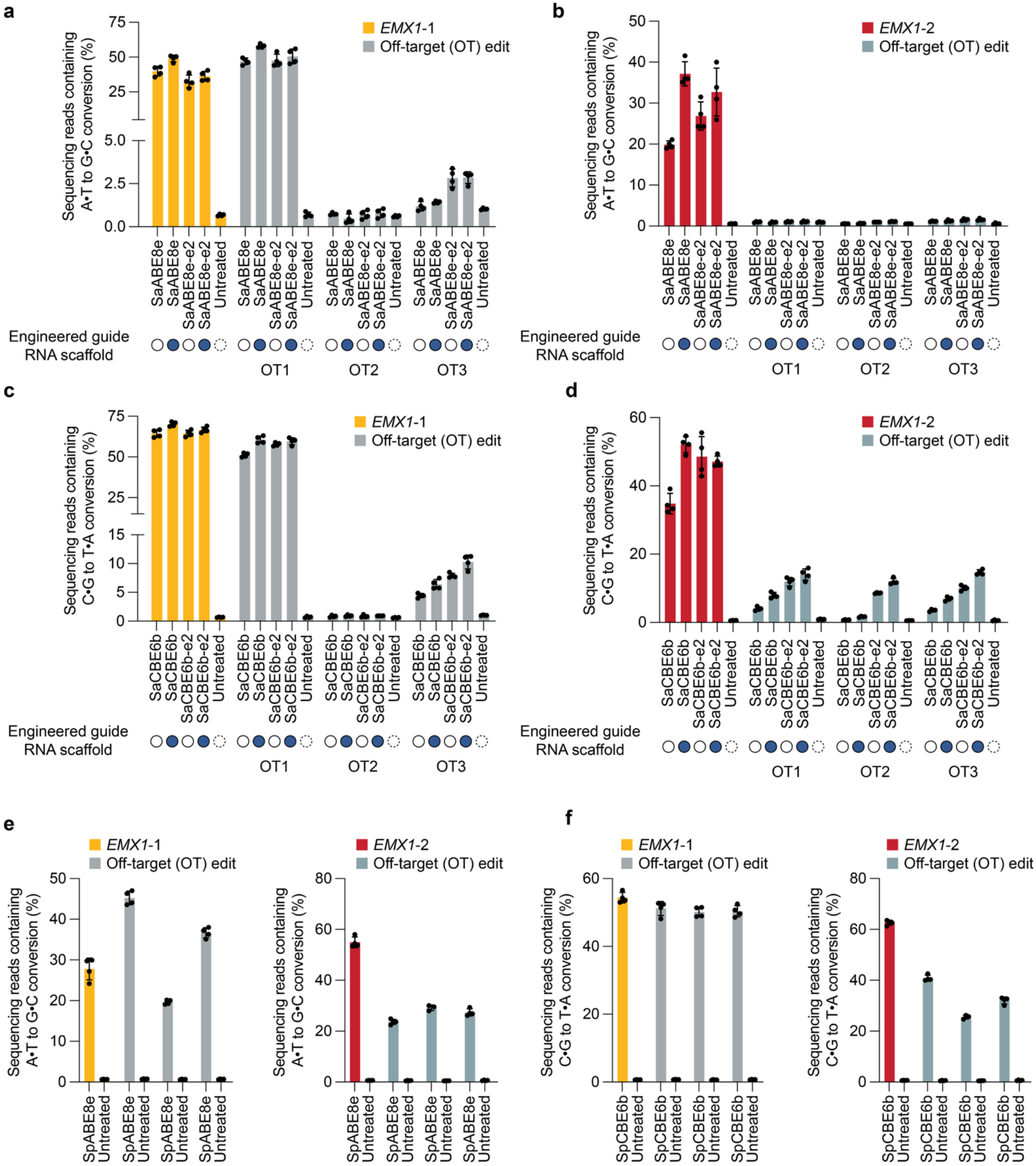
Characterization of off-target base editing activity. (**a**) Adenine base editing at the on-target *EMX1-1* site and three off-target sites after delivery of SaABE8e or SaABE8e-e2 with either the wild-type or engineered guide RNA scaffold. (**b**) Adenine base editing at the on-target *EMX1-2* site and three off-target sites after delivery of SaABE8e or SaABE8e-e2 with either the wild-type or engineered guide RNA scaffold. (**c**) Cytosine base editing at the on-target *EMX1-1* site and three off-target sites after delivery of SaCBE6b or SaCBE6b-e2 with either the wild-type or engineered guide RNA scaffold. (**d**) Cytosine base editing at the on-target *EMX1-2* site and three off-target sites after delivery of SaCBE6b or SaCBE6b-e2 with either the wild-type or engineered guide RNA scaffold. (**e**) Adenine base editing at *EMX1-1* and *EMX1-2* and three corresponding off-target sites after delivery of SpABE8e. (**f**) Cytosine base editing at *EMX1-1* and *EMX1-2* and three corresponding off-target sites after delivery of SpCBE6b. Data are plotted as the mean±SD of n=3 independent biological replicates.

**Extended Data Figure 7.**
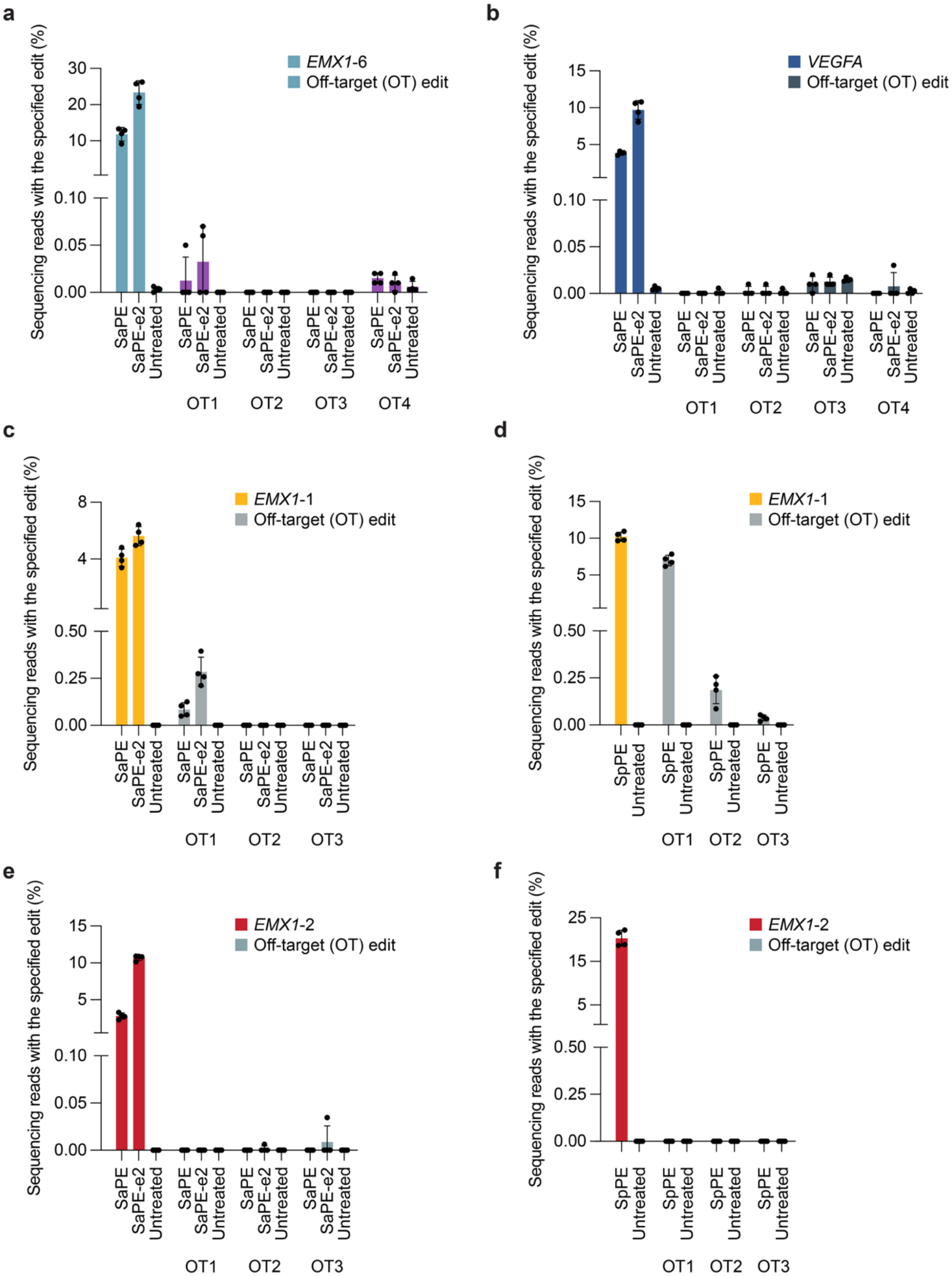
Characterization of off-target prime editing activity. (**a**) Prime editing efficiency at the on-target *EMX1-6* site and four off-target sites after delivery of canonical SaPE or SaPE-e2. (**b**) Prime editing efficiency at the on-target *VEGFA* site and four off-target sites after delivery of canonical SaPE or SaPE-e2. (**c**) Prime editing efficiency at the on-target *EMX1-1* site and three off-target sites after delivery of canonical SaPE or SaPE-e2. (**d**) Prime editing efficiency at the on-target *EMX1-1* site and three off-target sites after delivery of SpPE. (**e**) Prime editing efficiency at the on-target *EMX1-2* site and three off-target sites after delivery of canonical SaPE or SaPE-e2. (**f**) Prime editing efficiency at the on-target *EMX1-2* site and three off-target sites after delivery of SpPE. Data are plotted as the mean±SD of n=4 independent biological replicates.

**Extended Data Figure 8.**
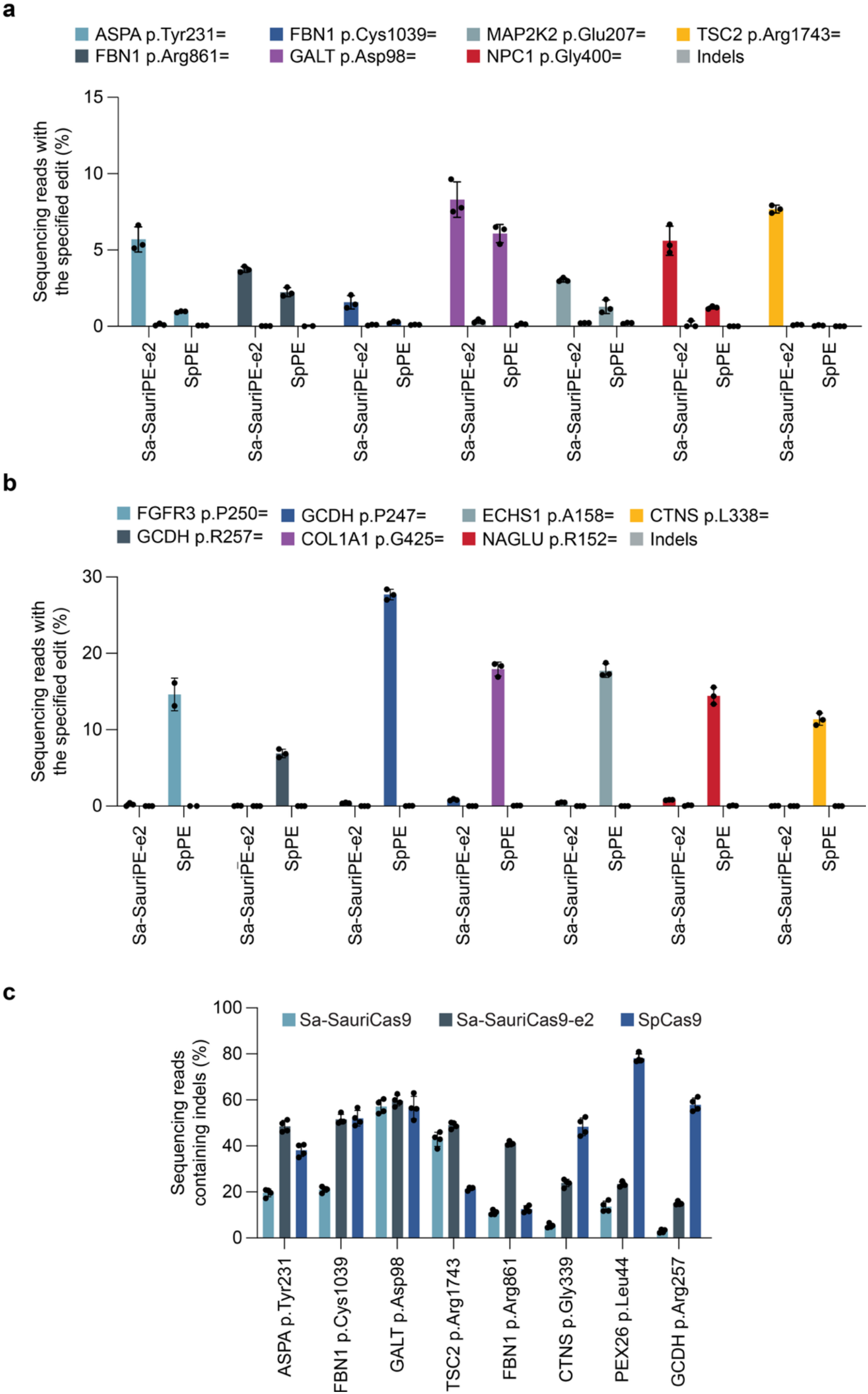
Validation of different prime editing efficiencies from Sa-SauriPE-e2 and SpPE at different endogenous genomic sites. Prime editing efficiencies at genomic sites selected from the pooled screen for which Sa-SauriPE-e2 outperformed SpPE (a) or SpPE outperformed Sa-SauriPE-e2 (b). Data are plotted as the mean±SD of n=3-4 independent biological replicates. (c) Indel formation at the indicated genomic loci following treatment with either wild-type Sa-SauriCas9, Sa-SauriCas9-e2 or SpCas9. Data are plotted as the mean±SD of n=3-4 independent biological replicates.

**Extended Data Figure 9.**
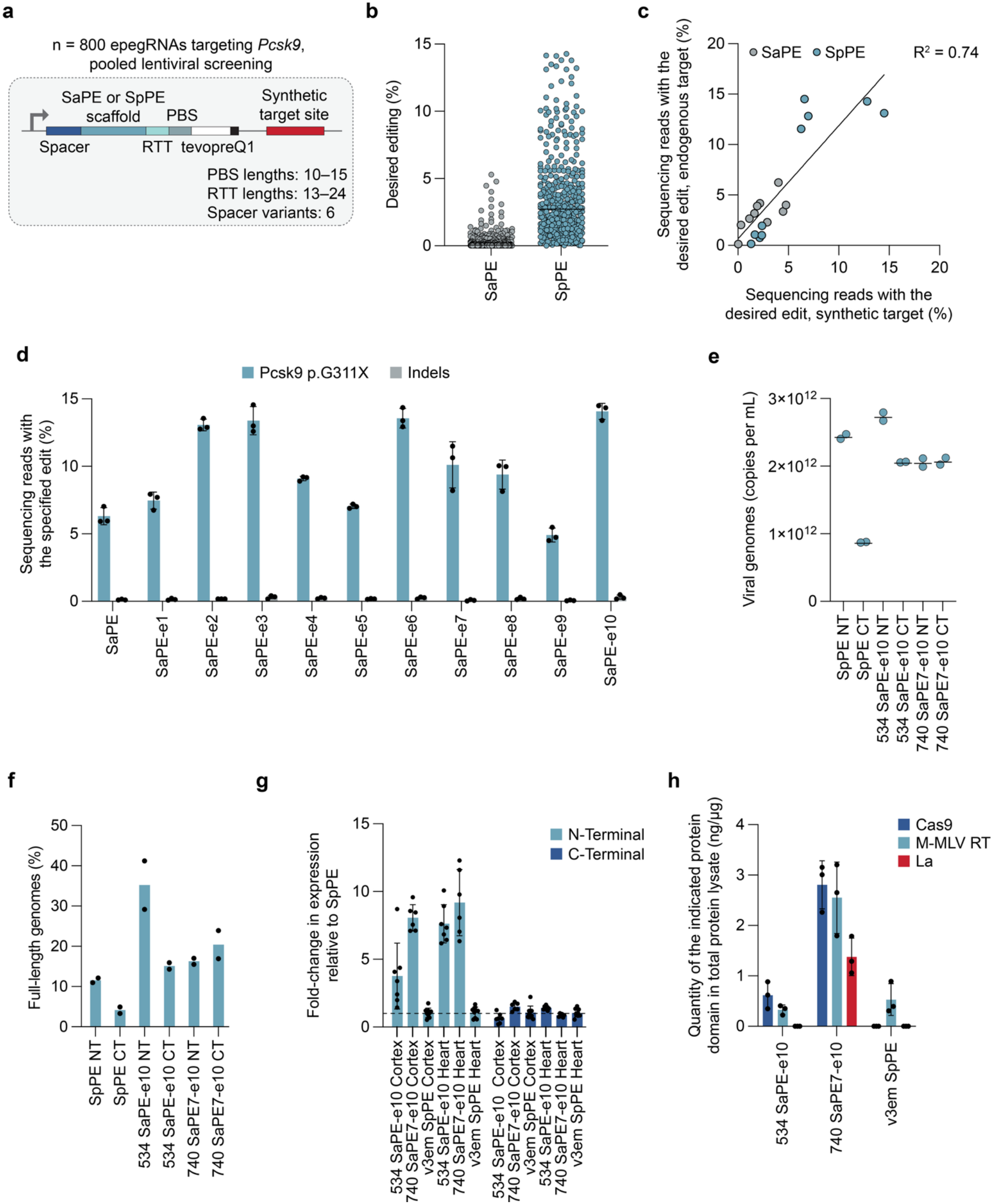
Optimization, AAV packaging, and *in vivo* expression of *Pcsk9*-targeting editing reagents. (**a**) Schematic illustrating the design of the lentiviral self-targeting library used to optimize editing reagents for both SaPE and SpPE. (**b**) Editing efficiencies of epegRNAs in the lentiviral self-targeting screen. Horizontal bars indicate the mean. (**c**) Validation of lentiviral self-targeting screen at the endogenous locus in B16 cells. (**d**) Prime editing efficiency with the lead epegRNA candidate using canonical SaPE and ten engineered SaPE variants. Data are plotted as the mean±SD of n=3 independent biological replicates. (**e**) AAV vector titers following identical parallel production for each *Pcsk9*-targeting construct evaluated *in vivo*. Horizontal bars indicate the mean. (**f**) Plot illustrating the percentage of nanopore sequencing reads mapping to the expected full-length AAV vector genome for each *Pcsk9*-targeting construct evaluated *in vivo*. Data are plotted as the mean±SD of n=2 independent biological replicates. **(g)** Engineered SaPE AAV architectures ameliorate the N-terminal expression deficit of v3em SpPE AAV in mouse cortex and heart, plotted as fold-change in AAV transgene expression using 2^-ΔΔCt^ method on 3 technical replicates per n=6-9 samples. Bars represent arithmetic means and error bars represent SD. ΔCt values are given in **Supplementary** Figure 6. (**h**) Mass spectrometry-based quantification of Cas9, M-MLV reverse transcriptase, and La protein abundance in cortical lysates following AAV delivery of the indicated split prime editors, assessing protein abundance from the two AAV vector halves. Protein abundance was normalized to total lysate protein. Data are presented as mean ±SD of n=3 independent biological replicates.

**Extended Data Figure 10.**
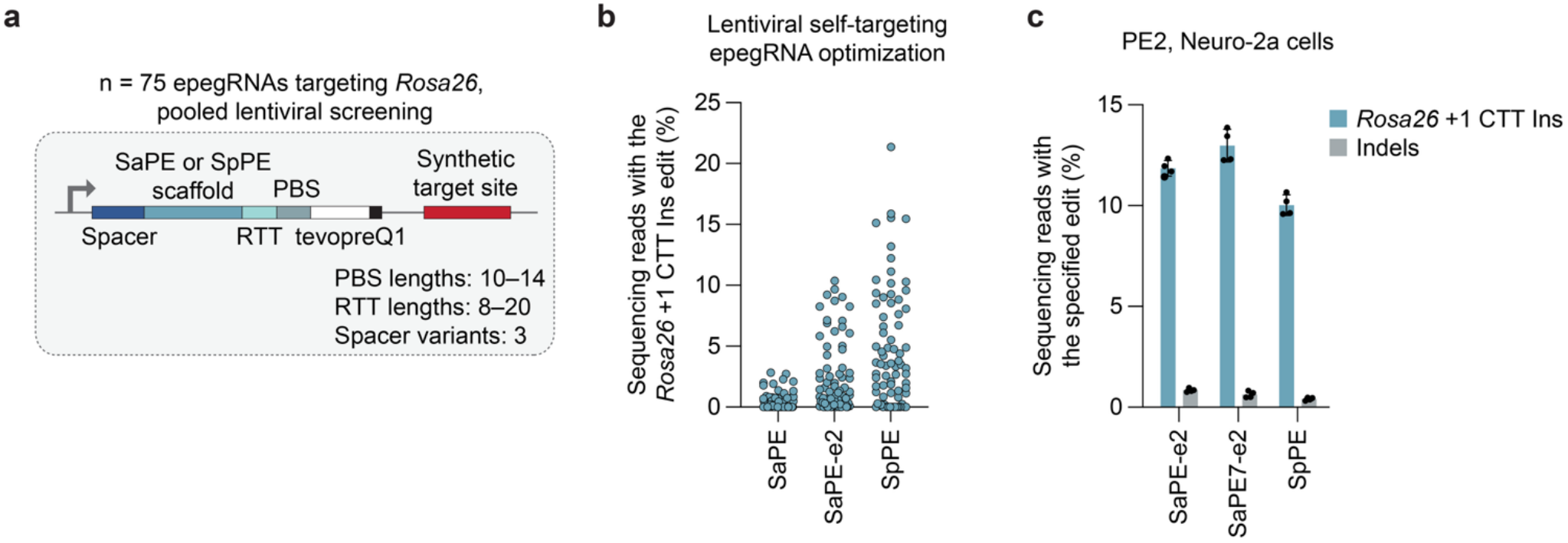
Optimization of *Rosa26*-targeting epegRNAs. (**a**) Schematic illustrating the lentiviral self-targeting library used to optimize epegRNA architecture for a +1 CTT insertion at the *Rosa26* locus. (**b**) Prime editing efficiencies of 75 epegRNA designs in the lentiviral self-targeting screen using SaPE, SaPE-e2 or SpPE. Each point represents an individual epegRNA design. (**c**) PE2-based prime editing efficiency and indel formation at the endogenous Rosa26 locus in Neuro-2a cells using the lead epegRNAs with SaPE-e2, SaPE7-e2 or SpPE. Data are plotted as the mean ±SD of n=4 independent biological replicates.

## Notes

### Competing Interest Statement

The authors have declared no competing interest.

