## Supplementary Information for "High-efficiency compact prime editors engineered by sequence-function mapping"




| | Page # |
| --- | ---: |
| **Supplementary Tables** | 2 |
| **Supplementary Figure 1** | 3 |
| **Supplementary Figure 2** | 4 |
| **Supplementary Figure 3** | 5 |
| **Supplementary Figure 4** | 6 |
| **Supplementary Figure 5** | 7 |
| **Supplementary Figure 6** | 8 |
| **Supplementary Figure 7** | 9 |

### Supplementary Tables (provided as separate Excel files)

**Supplementary Table 1.** Deep mutational scanning derived function scores of mutations in SaPE.

**Supplementary Table 2.** Deep mutational scanning mutability scores.

**Supplementary Table 3.** Fold change in activity of engineered SaPE variants

**Supplementary Table 4.** Saturation mutagenesis derived function scores of the SaPE epegRNA scaffold.

**Supplementary Table 5.** Arrayed validation of nominated SaPE epegRNA scaffold variants.

**Supplementary Table 6.** List of mutations present in final engineered SaPE enzymes.

**Supplementary Table 7.** Unprocessed editing values underlying Figure 3a,b.

**Supplementary Table 8.** Design and results of a self-targeting lentiviral prime editing screen assaying correction of pathogenic ClinVar variants using engineered SaPE enzymes.

**Supplementary Table 9.** HT-PAMDA rates of canonical and engineered SaCas9 enzymes for each possible 6N protospacer adjacent motif sequence.

**Supplementary Table 10.** Design and results of a self-targeting lentiviral nuclease screen assaying targeting of pathogenic ClinVar variants using engineered SaCas9.

**Supplementary Table 11.** Design and results of a self-targeting lentiviral adenine base editing screen assaying targeting of pathogenic ClinVar variants using engineered SaCas9-ABE8e.

**Supplementary Table 12.** Design and results of a self-targeting lentiviral cytosine base editing screen assaying targeting of pathogenic ClinVar variants using engineered SaCas9-CBE6b.

**Supplementary Table 13.** Design and results of a self-targeting lentiviral prime editing screen assaying the relative activities of SpPE and Sa-SauriPE-e2 across pathogenic ClinVar variants.

**Supplementary Table 14.** Unprocessed editing values from the complete epegRNA optimization for benchmarking prime editing activity of alternative Cas9 domains.

**Supplementary Table 15.** Design and results of a self-targeting lentiviral screen to optimize editing reagents for both SaPE and SpPE introducing the G311X variant at the mouse *Pcsk9* locus.

**Supplementary Table 16.** Results from mass spectrometry of mouse tissues treated with AAV-delivered SaPE-e10, SaPE7-e10 and SpPE prime editors.

**Supplementary Table 17.** Design and results of a self-targeting lentiviral screen to optimize editing reagents for both SaPE and SpPE introducing a +1 CTT insertion at the mouse *Rosa26* locus.

**Supplementary Table 18.** Oligonucleotides, epegRNA sequences, ngRNA sequences, and sgRNA sequences.

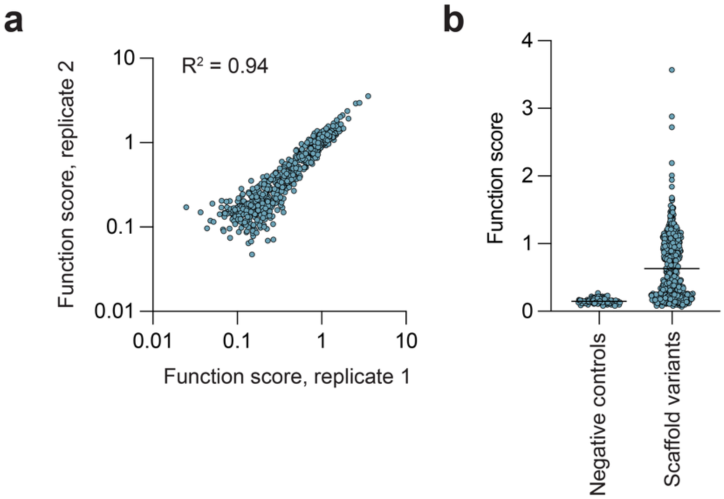


**Supplementary Figure 1. Reproducibility and control performance of the SaPE epegRNA scaffold saturation mutagenesis screen.** (**a**) Correlation of function scores measured across two biological replicates for each epegRNA scaffold variant in the saturation mutagenesis screen. Function scores were calculated as the enrichment of each epegRNA scaffold variant in the GFP-positive population relative to the bulk population, normalized to the enrichment of the canonical epegRNA scaffold sequence. (**b**) Function scores of randomized negative-control sequences and designed epegRNA scaffold variants, showing that negative-control sequences were inactive relative to most library members. Horizontal bars indicate the mean.

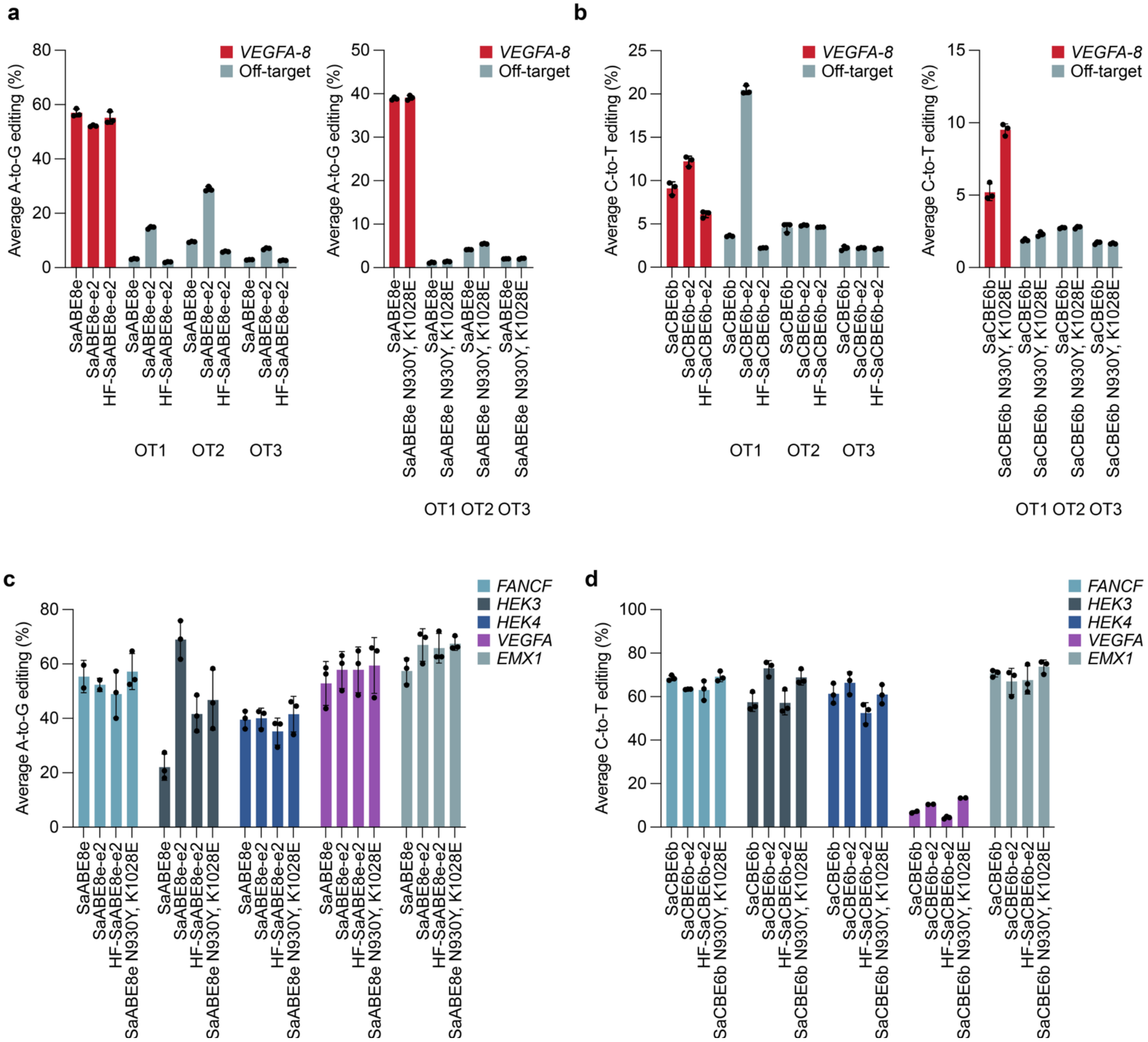


**Supplementary Figure 2. Mitigation of off-target base editing activity.** (**a**) Left, adenine base editing at the on-target *VEGFA-8* site and three off-target sites after delivery of SaABE8e, SaABE8e-e2 or HF-SaABE8e-e2. HF-SaABE8e-e2 contains the additional N260D high-fidelity variant. Right, adenine base editing at the on-target *VEGFA-8* site and three off-target sites after delivery of SaABE8e or SaABE8e variant containing the specified mutations. (**b**) Left, cytosine base editing at the on-target *VEGFA-8* site and three off-target sites after delivery of SaCBE6b, SaCBE6b-e2 or HF-SaCBE6b-e2. HF-SaCBE6b-e2 contains the additional N260D high-fidelity variant. Right, cytosine base editing at the on-target *VEGFA-8* site and three off-target sites after delivery of SaCBE6b or SaCBE6b variant containing the specified mutations. (**c**) Adenine base editing at the indicated endogenous loci. (**d**) Cytosine base editing at the indicated endogenous loci. Data are plotted as the mean±SD of n=3 independent biological replicates.

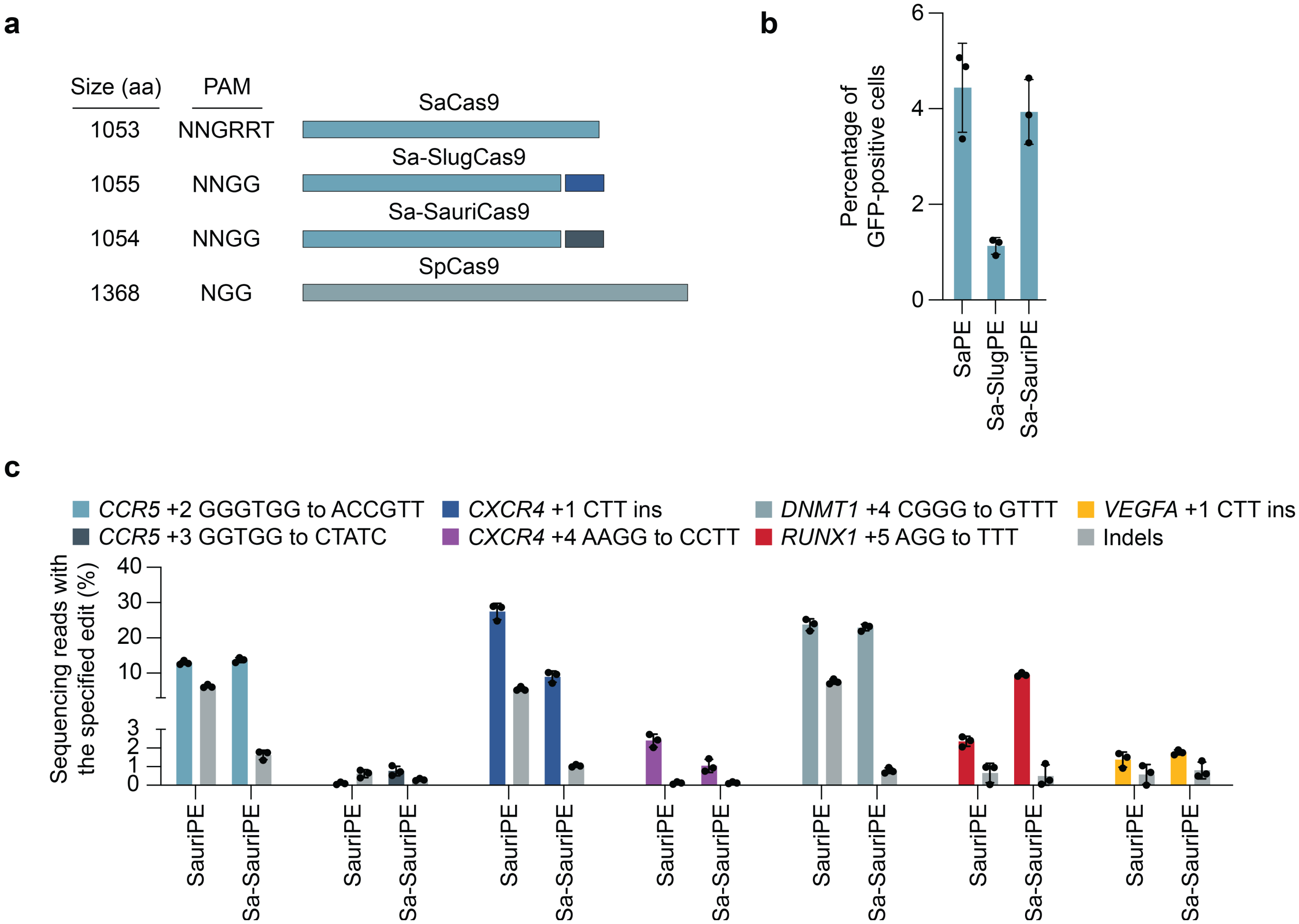



**Supplementary Figure 3. Prime editing with chimeric Cas9 domains.** (**a**) Schematic illustrating the chimeric Cas9 domains tested. (**b**) Percentage of GFP-positive cells generated by prime editing of a reporter construct in HEK293T cells with SaPE, Sa-SlugPE and Sa-SauriPE. Data are plotted as the mean±SD of n=3 independent biological replicates. (**c**) Prime editing efficiency at the indicated genomic loci with either SauriPE or Sa-SauriPE. Data are plotted as the mean±SD of n=3 independent biological replicates

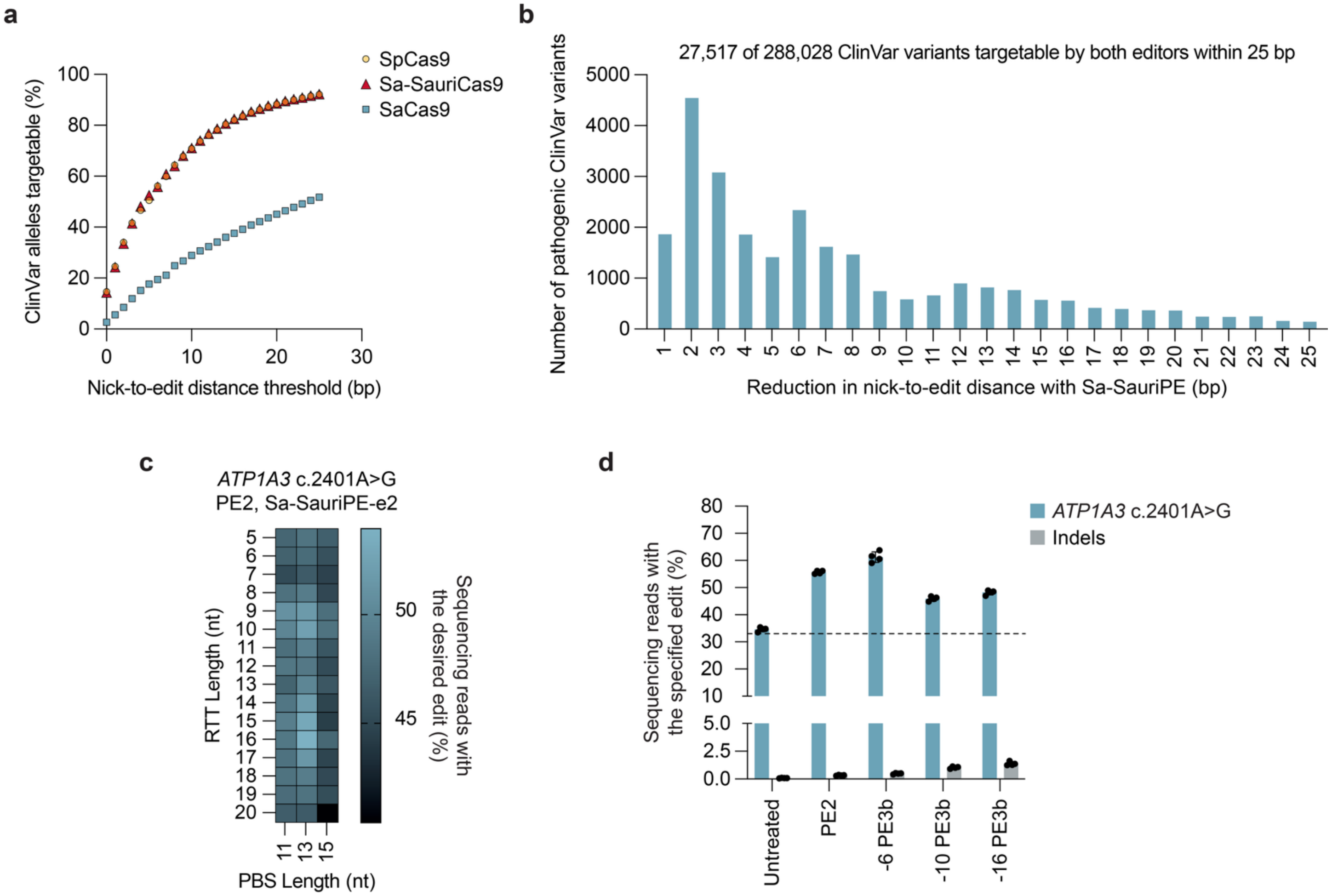


**Supplementary Figure 4. Sa-SauriPE-e2 enables access to pathogenic mutations that are difficult to edit with SaPE or SpPE.** (**a**) 314,891 human pathogenic variants from ClinVar were analyzed for nick-to-edit distance using the closest PAM for SpCas9, Sa-SauriCas9, and SaCas9. While SaCas9 enables editing of variants with suitable PAMs, Sa-SauriCas9 unlocks editing at a greater fraction of variants through its more common NNGG PAM. (**b**) Sa-SauriPE offers improved access to some sites due to a one-base shift in its PAM relative to SpPE. Of 288,028 pathogenic variants where prime editing with SpPE and Sa-SauriPE is possible with a nick-to-edit distance within 25bp, 27,517 variants (9.6%) are compatible with a +1 edit for Sa-SauriPE but require more distal spacers for SpPE. Histogram displays the difference in nick-to-edit distances for these variants. (**c**) RTT-PBS screen for a Sa-SauriPE-e2 corrective strategy for *ATP1A3* c.2401G>A (ATP1A3 p.D801N) in a heterozygous HEK293T cell line (triploid with one wild-type allele and two p.D801N alleles). Data are plotted as the mean±SD of n=4 independent biological replicates. (**d**) Optimization of a nicking guide RNA for a Sa-SauriPE-e2 corrective strategy for *ATP1A3* c.2401G>A (ATP1A3 p.D801N) in a heterozygous HEK293T cell line (triploid with one wild-type allele and two p.D801N alleles). Data are plotted as the mean±SD of n=4 independent biological replicates.

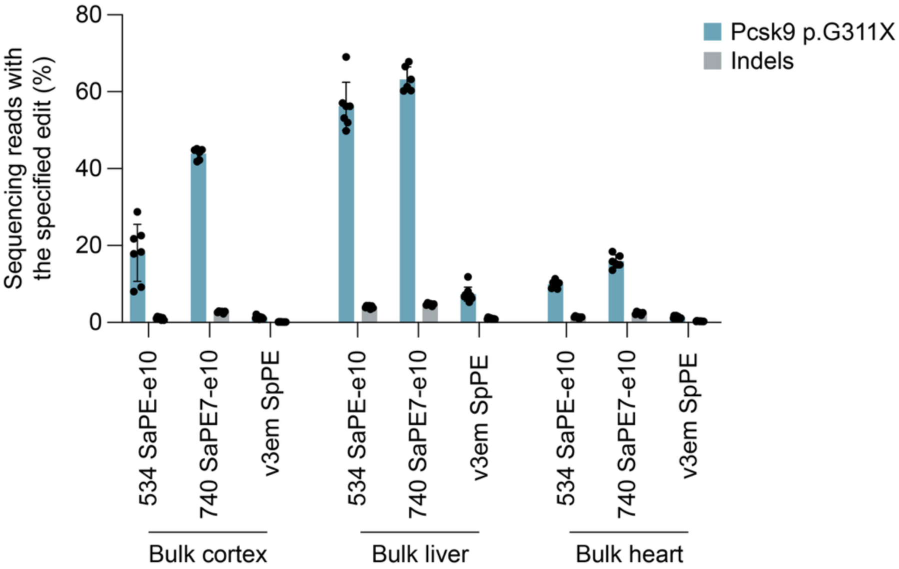


**Supplementary Figure 5. Independent replication of *in vivo* prime editing with SaPE.** Prime editing efficiency at the *Pcsk9* locus *in vivo* using SaPE-e10, SaPE7-e10 or SpPE. Data are plotted as the mean±SD of n=6, n=7, or n=9 independent biological replicates.

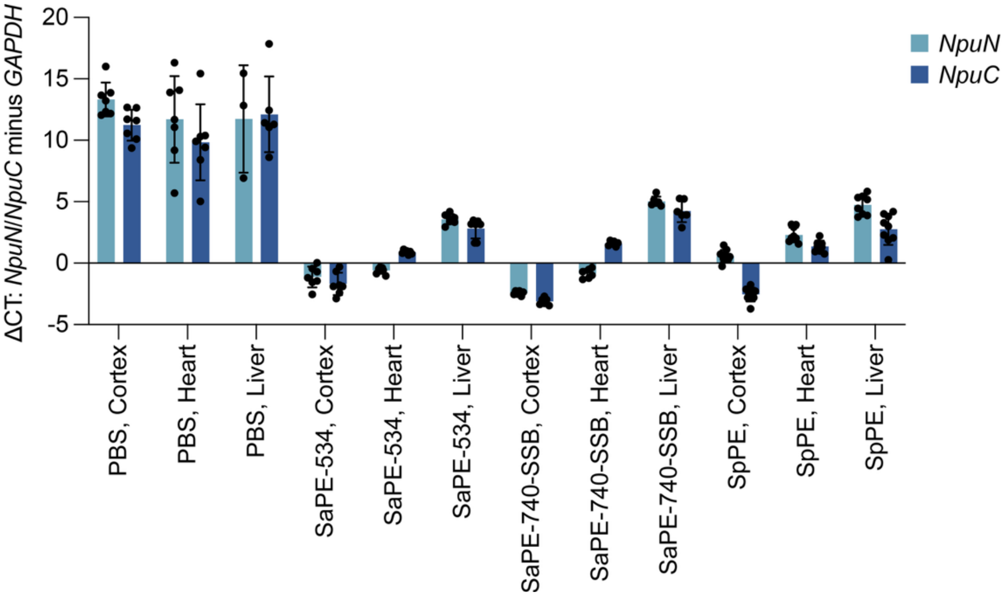


**Supplementary Figure 6. RT-qPCR of AAV transgene expression from SaPE and SpPE architectures in cortex, heart, and liver 3 weeks-post injection**. Data presented as ΔCT between AAV transgene (*NpuN* or *NpuC*) normalized to endogenous *Gapdh* reference. Each data point represents an individual mouse tissue sample, with values given as the mean of three RT-qPCR technical replicates.

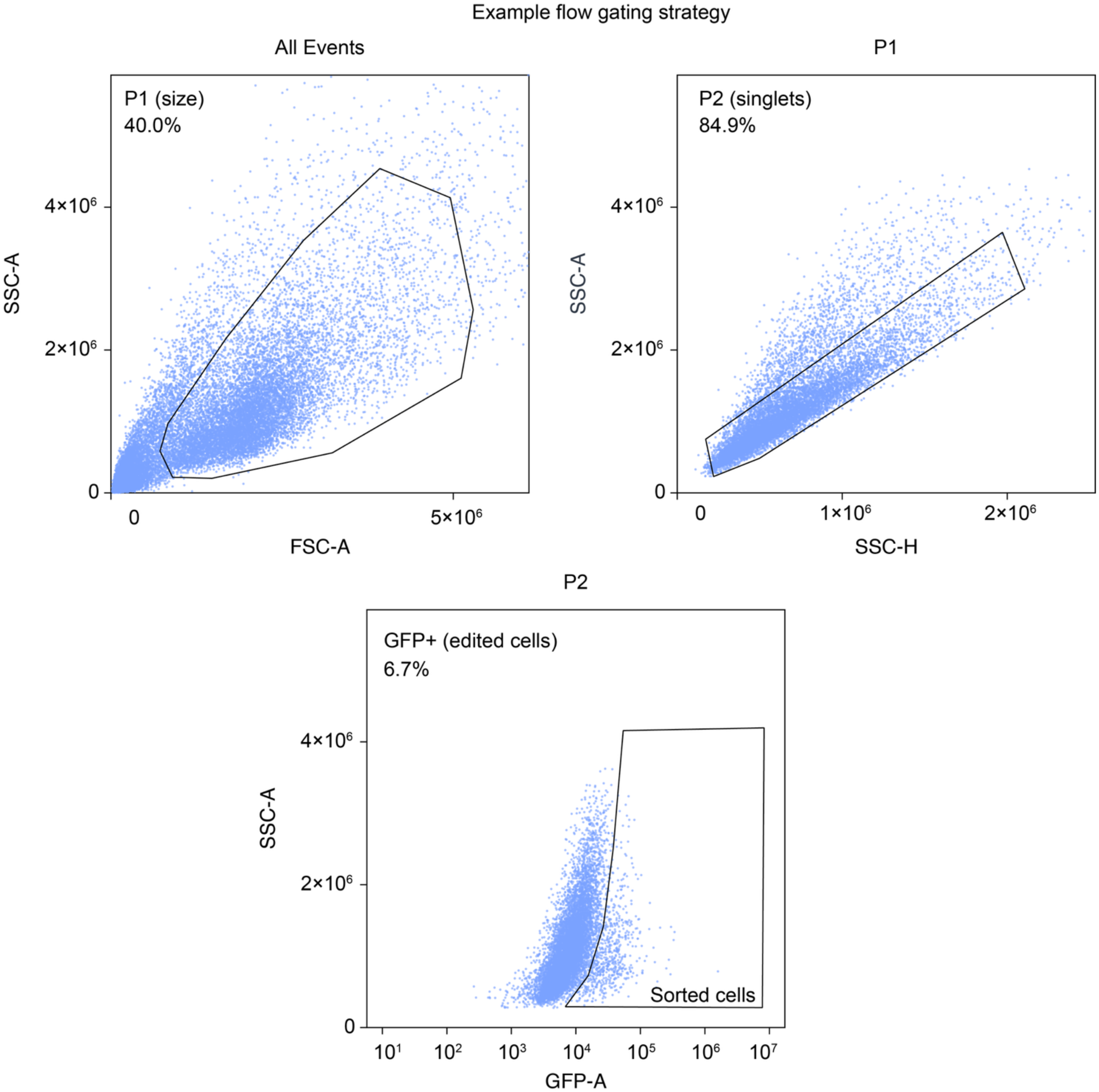


**Supplementary Figure 7. Representative gating strategy for fluorescence activated cell sorting**. Example cell sorting gating strategy for SaPE deep mutational scanning screens. Cells are first gated by size, then singlets are isolated, and GFP+ cells are sorted.
